# Fragment-to-lead expansion of FtsZ-binding hits reveals five druggable pockets and broad-spectrum antibacterial analogues

**DOI:** 10.64898/2026.12.03.771014

**Authors:** Xiaopeng Wang, Aisha Alnami, Paul Stapleton, Cameron M.L. Coleman, Indu R. Chandrashekaran, Raymond S. Norton, Timothy D. McHugh, Geoff Wells, Frank Kozielski

## Abstract

Tuberculosis (TB) is one of the infectious diseases that seriously threaten global public health. The emergence of multidrug-resistant tuberculosis (MDR-TB) and extensively drug-resistant tuberculosis (XDR-TB) has created an urgent need for new anti-tuberculosis drugs. Filamentous temperature-sensitive protein Z (FtsZ) plays an important role in bacterial cell division as it polymerises in a GTP-dependent manner to form the Z-ring, and contraction of the Z-rings leads to septum formation and cell division. As interfering with FtsZ function inhibits bacterial cell division, inhibitors of *Mycobacterium tuberculosis* FtsZ have the potential to be a new class of anti-tuberculosis drugs. We discovered various fragment hits that bind to FtsZ. Based on five structurally related bi-aryl hits, 104 commercially available analogues were used for soaking experiments with FtsZ crystals. Of those, 66 analogues bound to FtsZ at five distinct binding sites, including two previously undescribed pockets (BP4 and BP5) identified in this study. Microscale thermophoresis was used to estimate the binding affinity of fragment analogues to FtsZ, with the best ones having estimated *K*_d_ values of 300 μM. The best analogues interfered with FtsZ polymerisation and inhibited bacterial growth in *M. tuberculosis* and *M. abscessus* strains, as well as the Gram-negative and Gram-positive bacteria *Escherichia coli* and *Staphylococcus aureus*, respectively. These antibacterial analogues obtained by SAR-by-catalogue and structure-based design serve as a basis for the development of more potent compounds targeting bacterial FtsZ. Given their low molecular weight, these fragment-derived chemotypes offer clear scope for further fragment growing and merging to generate more potent, broad-spectrum antibacterial leads.

## Introduction

Tuberculosis seriously threatens global public health, causing high morbidity and mortality. In 2025, approximately 10.6 million people fell ill with tuberculosis and approximately 1.13 million people died from the disease (WHO, 2026). With the emergence of drug-resistant *Mycobacterium tuberculosis*, the treatment of tuberculosis has become more challenging. Antimicrobial resistance (AMR) is increasing at a rate that threatens the effectiveness of current therapies, with one in six laboratory-confirmed bacterial infections worldwide resistant to antibiotics in 2023, and resistance rising in more than 40% of the pathogen–antibiotic combinations monitored between 2018 and 2023, by an average of 5–15% per year (WHO, 2025; Wise, 2025). This progressive erosion of antibiotic efficacy complicates infection management and underscores the urgent need to discover and develop novel antibacterial agents.

FtsZ is the bacterial homologue of mammalian tubulin and is highly conserved in bacteria. It is an essential cell division protein that plays a crucial role in cell division, possessing both GTPase and polymerisation/depolymerisation activities (Shih & Rothfield, 2006). In the presence of GTP, FtsZ subunits polymerise at the cell centre to form the Z-ring, and the contraction of the Z-ring forms the septum, completing cell division (RayChaudhuri & Park, 1992). Abnormal polymerisation and/or GTPase activity can lead to Z-ring abnormalities, thereby inhibiting cell division (Anderson et al., 2004; Stricker et al., 2002).

Several research groups have developed FtsZ inhibitors targeting bacterial cell division based on natural products, synthetic small molecules, and nucleotides (Alsayed & Gunosewoyo, 2023; Benedetta et al., 2024). However, many of these hits exhibit ’false positive’ and ’irreproducible activity’ (Anderson et al., 2012; Reynolds et al., 2004; White et al., 2002). Progress in this field has been hindered by the lack of structural data, such as crystallographic data on FtsZ-inhibitor complexes. Currently, only the binding site of the inhibitor PC190723 (Matsui et al., 2012; Tan et al., 2012) and related compounds (Bryan et al., 2023; Fujita et al., 2017) have been described for *Staphylococcus aureus* FtsZ, and no such binding sites have been identified in other bacterial species (Fujita et al., 2017). Recently, two novel binding sites have been structurally described in the ternary *M. tuberculosis* FtsZ-GDP-4-hydroxycoumarin (PDB entry 6Y1U) and the FtsZ-GTPγS-4-hydroxycoumarin complexes (PDB entry 6Y1V) (Alnami et al., 2021).

In this project, we aim to transform fragment hits binding to FtsZ into more potent analogues using a structure-activity-relationship (SAR)-by-catalogue approach. For this purpose, *M. tuberculosis* FtsZ was expressed, purified, and crystallised. Structurally related analogues of initial bi-aryl fragment hits were purchased and soaked into FtsZ. X-ray data were collected and processed, and analogues that bound to FtsZ were identified. Subsequently, we determined their binding pockets and performed an SAR study by using microscale thermophoresis (MST) to estimate the binding affinity of analogues to FtsZ. The most potent analogues were subjected to polymerisation/depolymerisations assays and were evaluated for antimicrobial activities against mycobacteria and selected Gram-positive and Gram-negative bacteria.

## Material and Methods

### Expression, purification and crystallisation of M. tuberculosis FtsZ

FtsZ was expressed, purified and crystallised as described recently (Alnami et al., 2021).

*Analogue selection and purchase for SAR-by-catalogue.* In this study bi-aryl-related analogues were selected based on five fragment hits (Fig 1a). These fragments were used for crystal soaking, data collection and structure determination. In total, after four rounds of optimisation we selected 104 benzene and five-membered ring analogues. Analogues were purchased from Enamine and Molport or extracted from our in-house fragment library (ten analogues). The purity of purchased analogues was > 95% as confirmed by vendors or tested by LC-MS. The analogues were prepared as 200 mM stocks in DMSO, a complete list of the chemical structures, their names and vendors are shown in Table S1 of the Supplementary Material.

**Figure 1.**
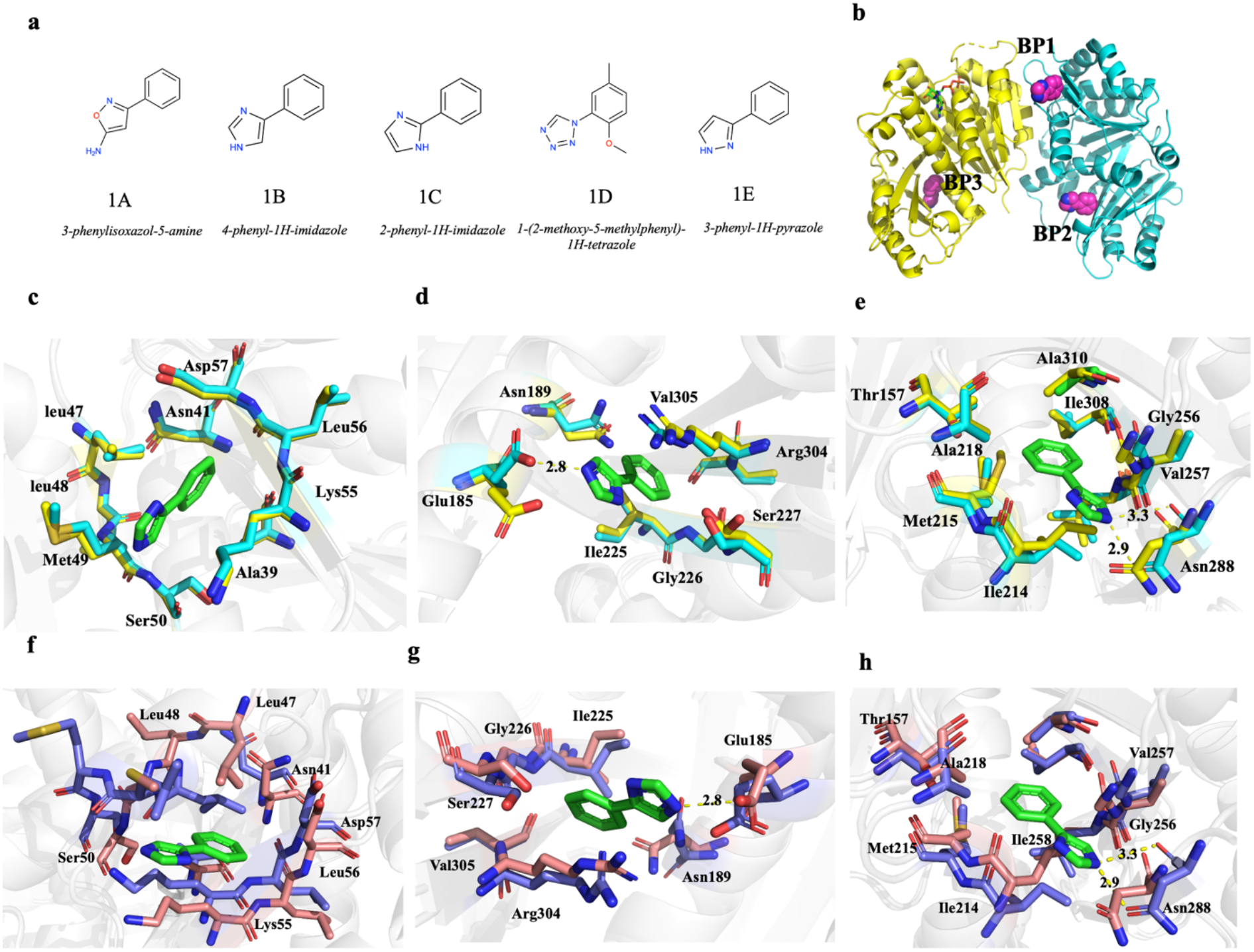
**a**) Five chemically related fragment hits identified by NMR containing a phenyl ring linked to a five-membered heterocyclic ring system: 1A, 3-phenylisoxazol-5-amine; 1B, 4-phenyl-1H-imidazole; 1C, 2-phenyl-1H-imidazole; 1D, 1-(2-methoxy-5-methylphenyl)-1H-tetrazole; and 1E, 3-phenyl-1H-pyrazole. **b**) Arrangement of the two FtsZ subunits showing the three fragment binding sites shaded in purple on GDP-bound (yellow) and nucleotide-free FtsZ (cyan). Magnification of overlays of the three identified binding sites (yellow) with native FtsZ (blue) for **c**) BP1, **d**) BP2 and **e**) BP3. Magnification of overlay of nucleotide-free (pink) and nucleotide-bound (purple) FtsZ for **f**) BP1, **g**) BP2 and **h**) BP3. Fragment 1B (4-phenyl-1H-imidazole) is shown as green sticks in panels c–h.

### Analogue soaking into FtsZ crystals

The soaking condition contained 0.4 M ammonium acetate and 0.1 M Na citrate, pH 5.8, 30% PEG4000, supplemented with 15% DMSO, at a final analogue concentration of 30 mM. After soaking FtsZ crystals with analogues for 30 min, crystals were pulled out of the crystallisation drops using 100-200 μm loops, frozen in liquid nitrogen and stored in pucks kept in a dewar filled with liquid nitrogen, for subsequent data collection.

### Data collection, processing and structure determination

Diffraction data for FtsZ-analogue complexes were collected at the Diamond Light Source (DLS), Oxfordshire, and the European Synchrotron Radiation Facility (ESRF), Grenoble, France. Unattended Data Collection (UDC) was conducted at a wavelength of 0.9763 Å (12.700 keV). Data were automatically processed with several programs including fast_dp, xia2 3dii, autoPROC (Vonrhein et al., 2011), and xia2 dials (Gildea et al., 2022). Data were selected for analysis based on high resolution, high data completeness (over 95%) and CC half values > 0.5. Data processing was followed by molecular replacement (MR) implemented in PHASER from the Phenix software package (Adams et al., 2013) using the published binary FtsZ-GDP structure (PDB entry 6YM1) as a search model, followed by refinement in Phenix. CCP4 (Agirre et al., 2023) was used for ligand building and further refinement, including fitting of water molecules and ligands. The complexes were manually refined using Coot (Logan, 2020).

Diffraction data for the bromine-containing analogues were collected at the tunable beamline I04 (DLS) at a wavelength of 0.9050 Å (13.700 keV, above the Br K-edge to maximise the anomalous signal). Data were automatically processed as described above. PDB entry 6YM1 was provided in ISPyB to initiate the MR pipeline DIMPLE (Keegan R., 2015). Subsequently, ANODE (Thorn, 2017) was used to generate an anomalous Fourier difference map. The ANODE maps were downloaded from ISPyB and Coot was used to inspect the maps for the presence of a bromine signal above 4σ and to determine the orientation of various ligands. CCP4 (Winn et al., 2011) was used for ligand building and further refinement was accomplished with REFMAC (Murshudov et al., 2011).

### Microscale thermophoresis (MST) assay for the estimation of K_d_ values

MST was used to estimate the binding affinity between FtsZ and analogues (Rainard et al., 2018). Histag FtsZ was labelled using a Red-Tris-NTA dye 2^nd^ Generation His-Tag Labelling Kit (catalogue number MO-L018, NanoTemper Technologies). The ratio of dye to FtsZ was 1:8. A solution of 30 μL of 800 nM FtsZ in MST buffer (25 mM HEPES pH 7.2, 50 mM NaCl, 0.1 mM EDTA, 1 mM DTT and 5% glycerol) was prepared and mixed with 30 μL of 100 nM dye (diluted with PBS-T, 2 μL dye plus 98 μL PBS-T) to a final total volume of 60 μL with an FtsZ concentration of 400 nM. The 60 μL mixture was incubated at room temperature for 30 min to label FtsZ, followed by centrifugation at 13,000 × g (Heraeus/Kendro Lab biofuge PICO benchtop centrifuge) for 10 min at 4 °C. A 10-fold dilution yielded 600 μL of 40 nM labelled FtsZ. Incubations for the assay were performed either in 8-well PCR tubes or 384-well microplates. For each analogue, 70 μL of a 20 mM solution of ligand was prepared (7 μL of a 200 mM stock dissolved in DMSO, diluted in 63 μL of MST buffer). DMSO (100 μL) was diluted with MST buffer (900 μL) as ligand buffer. 20 μL of each 20 mM analogue solution was serially diluted with ligand buffer in PCR tubes to obtain sixteen sequential 10 μL dilutions (10% DMSO). Then, 10 μL of the 40 nM labelled FtsZ solution was added to each diluted analogue, thoroughly mixed, and brought to a final volume of 20 μL for MST analysis with 20 nM labelled FtsZ, resulting in analogue concentrations from 10 mM to 306 nM in the presence of 5% DMSO. The prepared samples were incubated at room temperature for 30 min, followed by centrifugation at 3739 × *g* (Fisherbrand™ Centrifuge GT4R and Thermo Scientific™ TX-1000 Rotor) for 10 min at 4 °C. The samples were loaded into Monolith Capillaries (catalogue number MO-K022, NanoTemper Technologies) and analysed using the Monolith NT.115 instrument. MST measurements were performed using MO.Control software, and the data were processed with MO.Affinity Analysis software. Each analogue was tested in triplicate.

### Right angle scattering assay to observe polymerisation and depolymerisation dynamics of FtsZ

FtsZ polymerisation was monitored by right-angle light scattering (White et al., 2000) using a Horiba FluoroMax-4 spectrometer (Horiba Scientific). Both excitation and emission wavelengths were set to 400 nm with a slit width of 2 nm. FtsZ was diluted to a final concentration of 10 μM in polymerisation buffer containing 50 mM MES (pH 6.5), 5 mM MgCl₂ and 50 mM KCl. The sample was transferred into a quartz cuvette and incubated at room temperature for 6 min to establish a stable baseline. Polymerisation was initiated by the addition of GTP to a final concentration of 0.1 mM. Test compounds were prepared from a 4 mM stock solution and diluted as required to final concentrations of 3, 2, 1, 0.5 and 0.25 mM, depending on compound solubility, while maintaining a constant final DMSO concentration of 4% (v/v). The cuvette was gently mixed immediately after compound addition and returned to the spectrometer. Light scattering intensity was recorded at 1 s intervals for 30 min at room temperature. The resulting data were plotted as light scattering intensity versus time and analysed using Origin 2025b.

### Antibacterial activity

The testing of two compounds was undertaken using a microbroth dilution method for MIC determination in *M. tuberculosis* and *M. abscessus*. The two compounds were provided in DMSO at a stock concentration of 200 mM. Both aliquots were stored at -20 °C. All testing was performed using Non-treated ThermoFisher Nunc™ 96-Well Polystyrene Round Bottom Microwell Plates (Ref: 268200), BD Difco™ Middlebrook 7H9 broth (Ref: 271310), and BD Middlebrook OADC (Ref: 212351). The *M. tuberculosis* strain was H37Rv (ATCC27294) and the *M. abscessus* strain was NCTC13031 both sub-cultured on solid 7H10 agar (Ref: M0303-500G). For both compounds, an intermediate dilution in 7H9:OADC was prepared, which was then serially diluted across the microtiter plate, giving a final concentration of <1% DMSO in all wells once inoculated. Sixteen drug concentrations were tested, between 256 µg/mL (1.15 mM) and 0.008 µg/mL (36 nM), each in triplicate. A separate drug control plate with Bedaquiline as a positive control was used.

### Escherichia coli

JM101 [AcrAB-TolC-positive; efflux pump] and *Staphylococcus aureus* ATCC 25923 (methicillin susceptible) were obtained from New England Biolabs, UK, and the American Type Culture Collection via LGC Standards, UK, respectively. A suspension of each organism was prepared from an overnight plate culture (tryptone soya agar) in phosphate buffered saline and adjusted to an absorbance reading at 600 nm of 0.1, which is approximately equivalent to 1 x 10^8^ colony-forming units (CFU) per mL. The cultures were further diluted 1:100 in Mueller-Hinton broth (Oxoid, United Kingdom) before 50 µL being used to inoculate each well of a 96-well plate that contained diluted samples of the test compounds. Compounds were evaluated over a 2-fold dilution range from 2 mM to 1.95 µM. Stocks of the samples were prepared in 100% DMSO at 200 mM before being diluted in Mueller-Hinton broth. The highest concentration of DMSO present was 1%, which has been shown previously not to inhibit the growth of the microorganisms (data not shown). Inoculated plates (total volume of 100 µL containing 5 x 10^5^ CFU/mL) were incubated at 37 °C for 16 h, with the MIC being recorded as the lowest concentration where growth was not visible (unless otherwise indicated). Ampicillin and vancomycin were used as quality control compounds for *E. coli* and *S. aureus*, respectively.

## Results and Discussion

Previously, fragment-based screening of *M. tuberculosis* FtsZ using NMR techniques had led to the discovery of structurally related hits, in which a phenyl group is connected to a variety of 5-membered heterocyclic ring systems such as isoxazole, imidazole, tetrazole and pyrazole (PDB IDs 50UJ (fragment 1A), 50UL (fragment 1B), 34TP (fragment 1C), 50UG (fragment 1D), and 50UI (fragment 1E)) (Fig 1a). We therefore determined the crystal structures of the five FtsZ-hit complexes by soaking the fragment hits into FtsZ. Data collection for fragment hits and their analogues is summarised in Table S2 of the Supplementary Material. We also attempted to determine *K*_d_ estimates for the five fragment hits using MST. The pyrazole hit had a *K*_d_ value of 12.2 ± 4.9 mM. Fragment hits for the other initial fragment scaffolds showed either estimated *K*_d_s of > 10 mM, fitting of the curves failed, or the signal-to-noise was too low, indicating weak binding at best for the initial hits.

### Initial fragment hits bind to three distinct sites on FtsZ

These five fragment hits bind to three distinct binding sites, two of which are located in nucleotide-free FtsZ and one in the GDP-bound subunit (Fig 1b). To investigate potential structural changes between native and fragment bound FtsZ, we overlayed these sites with the native FtsZ structure. Although the sites in the native FtsZ are slightly more restricted, there are no significant differences, and we did not observe major structural changes, indicating that these fragments do not interact by induced fit (Fig 1c-e). To further investigate binding selectivity of fragment hits for the nucleotide-free or bound forms of FtsZ, we overlayed the binding site regions of nucleotide-free and nucleotide-bound FtsZ. In these cases, structural changes are readily visible between nucleotide-free and bound forms, which clearly explain the observed nucleotide-dependent selectivity (Fig 1f-h).

### Structure-Activity-Relationship (SAR)-by-catalogue

Having structurally and biophysically characterised five related fragment hits, we conducted a SAR-by-catalogue study. In total, we soaked 104 commercially available analogues into FtsZ crystals, collected diffraction data and determined their structures. From those, 66 yielded FtsZ-analogue complexes, resulting in a total of 71 complexes when including the original fragment hits. Data collection and refinement statistics for all analogues are summarized in Table S2 of the Supplementary Material. As all tested tetrazole-based analogues did not bind to FtsZ anymore, they will not be further discussed here.

The results for the isoxazole analogues are summarised in Table S3. Several analogues with substituents at the *ortho*-position of the benzene ring, including chlorine, bromine, methyl, and methoxy, demonstrated binding to FtsZ. For 1A2, the nitrogen atom within the five-membered heterocycle formed a hydrogen bond with Glu185 in BP2, suggesting a stabilising interaction. Two analogues had *meta*-substituents on the benzene ring. Analogue 1A5, bearing a fluorine substituent, was capable of interacting with both binding pockets 1 (BP1) and 2 (BP2). The largest group of isoxazole-containing compounds consists of *para*-substituted analogues. The bromine-substituted analogue 1A9 formed a hydrogen bond with Glu185 at BP2. 1A7, with a fluorine substituent, demonstrated broad site affinity, binding to all three binding sites, making hydrogen bonds with Asn288 in BP1 and Glu185 in BP2. However, *para*-substituted analogues bearing methyl (1A10), ethyl (1A11), isopropyl (1A12), hydroxyl (1A13), methoxy (1A14), or trifluoromethyl (1A15) groups did not bind to FtsZ. Amongst the analogues with modifications at the five-membered heterocyclic ring, 1A16, which contained a methyl substituent, bound to all three binding sites. However, analogues 1A17 (hydroxyl), 1A18 (methoxy), and 1A21 (methylamine), each containing a para-chloro substituent on the benzene ring and a substituted heterocyclic ring, retained the ability to bind to BP2. Remarkably, 1A21 also bound to a previously uncharacterised site, designated as binding pocket 4 (BP4) (Fig 2a-c).

**Figure 2.**
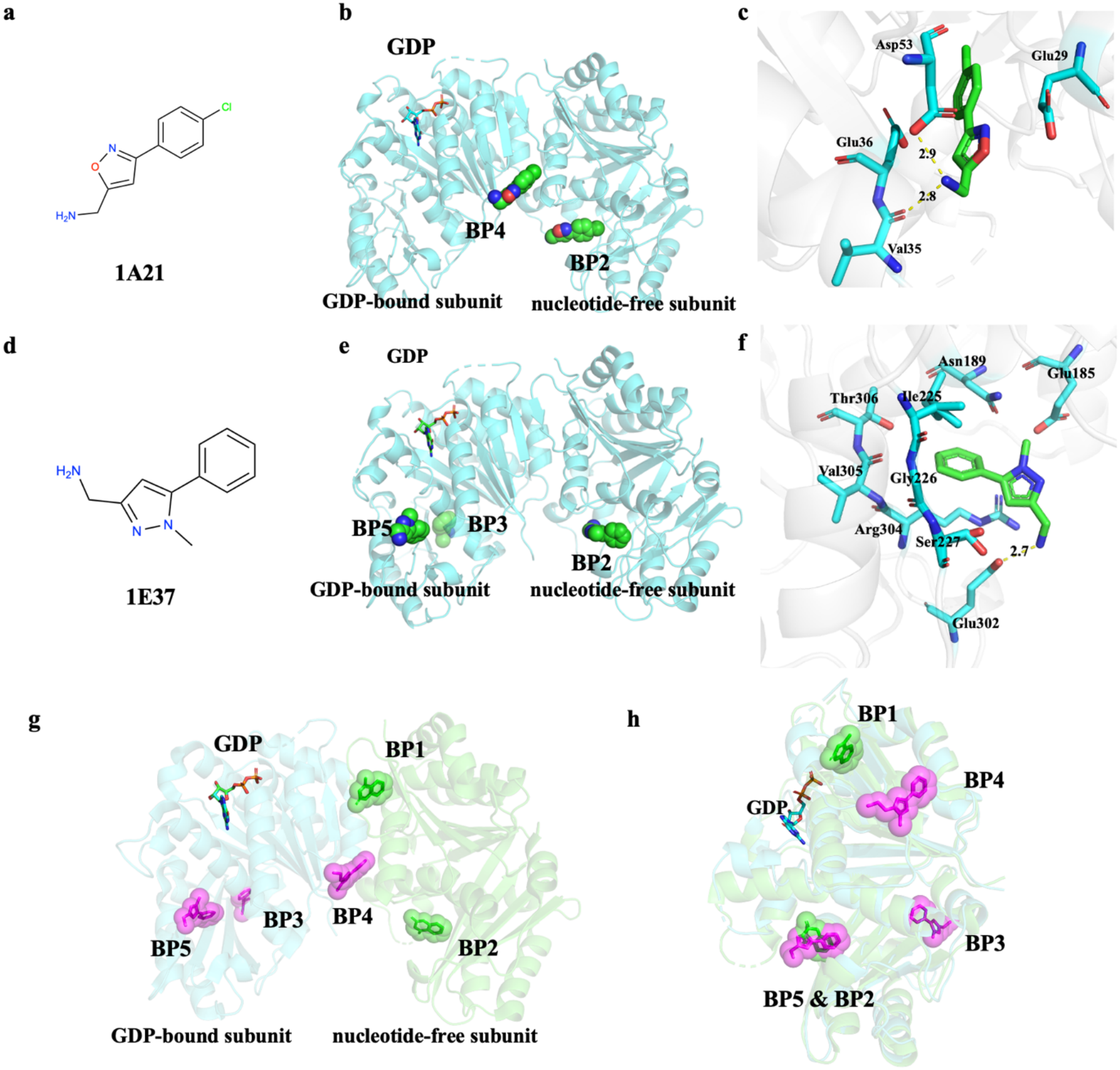
Identification of two novel binding sites on FtsZ. **a)** Chemical structure of analogue 1A21. **b)** Overview of binding sites for 1A21. **c)** Magnification of new binding site (BP4). **d)** Chemical structure of analogue 1E37. **e)** Overview of binding sites for 1E37. **f)** Magnification of new binding site (BP5). **g)** Overlay of the five binding sites on FtsZ with the previously published 4-hydroxycoumarin-bound structure (PDB entry 6Y1U). **h)** Comparison of the three binding sites BP3, BP4 and BP5 in nucleotide-bound FtsZ and comparison to the two binding sites BP1 and BP2 in nucleotide-free bound FtsZ. Molecules bound to BP3, BP4 and BP5 are coloured in purple, while analogues binding to BP1 and BP2 are shown in green.

For 4-phenyl-1*H*-imidazole analogues (Table S4), most analogues bearing *para*-substitutions bound to BP2. In particular, the nitrogen atom (pyrrole-like N) on the five-membered ring in 1B4 and 1B7 formed hydrogen bonds with Glu185 in BP2. In addition, 1B5 also bound to BP5. 1B7 displayed dual binding to both BP1 and BP2. Among this subgroup of analogues, 1B6 is the only analogue capable of interacting with BP3, forming a hydrogen bond with Asn288. All analogues bearing *ortho*-substitutions bound to FtsZ. These compounds consistently target BP2, forming hydrogen bonds with Glu185. Additionally, both 1B7 and 1B8 extended their interactions to BP1. Analogues featuring modifications at the five-membered heterocyclic ring predominantly showed binding to BP2. Both 1B16 and 1B13 form hydrogen bonds with Glu185 at BP2, with 1B13 additionally possessing a *para*-methyl substituent on the benzene ring. 1B12 exhibits simultaneous binding to BP2 and BP3 by forming hydrogen bonds with Glu185 and Asn288. The presence of an amine group at the *para*-position of the benzene ring in 1B14 facilitates the formation of two hydrogen bonds with Thr306 and Val305. Analogue 1B17 contains two benzene rings and maintains binding to both BP2 and BP3.

The chemical structures of 2-phenyl-1H-imidazole analogues are shown in Table S5. Analogues bearing *ortho*-substituents on the benzene ring, such as 1C1 (bromine-substituted) and 1C2 (chlorine-substituted), demonstrated affinity for both BP1 and BP2. For analogues with substitutions within the *meta*- and *para*-positions, binding was largely abolished. However, 1C9 (fluorine-substituted) and 1C10 (chlorine-substituted) retained binding affinity for BP2, with 1C9 also engaging with BP1. Finally, a methyl substitution at the five-membered heterocyclic ring, as seen in 1C14, preserved binding to BP1 and BP2, highlighting the permissive nature of certain small, hydrophobic modifications at this location.

The chemical structures of pyrazole analogues are shown in Table S6. With 35 binding pyrazole analogues, this represents the largest analogue series examined. Among compounds bearing para-substitutions on the benzene ring, the majority retained binding to FtsZ. Notably, 1E6, containing an amino substituent, formed two hydrogen bonds with Val305 and Glu185 at BP2. All analogues bearing meta-substitutions on the benzene ring also retained binding capability and consistently interacted with BP1. Several of these, namely 1E10 (methyl), 1E13 (bromine), and 1E14 (chlorine), also exhibited affinity for BP2. Compound 1E11 formed a hydrogen bond with Leu48 in BP1, whereas 1E13 formed a hydrogen bond with Glu185 in BP2. As ortho-substituted analogues are not readily commercially available, we were unable to obtain compounds bearing a single substituent at the ortho position of the benzene ring. Among analogues containing a single substitution on the five-membered pyrazole ring, most retained binding to FtsZ, with the exception of 1E26, whose bulky phenyl substituent may sterically hinder binding. Substitution at the C3 position of the pyrazole ring with either bromine (1E17) or methyl (1E18) enabled binding to all three known binding pockets. Interestingly, replacement of these substituents with an amino group (1E16), a fluorine atom (1E19), or a hydroxyl group (1E20) at the same position restricted binding to BP1, BP3, and BP2, respectively. In contrast, substitutions at the C5 position produced distinct binding profiles. Compound 1E23, bearing an amino substituent, bound to all three binding pockets, whereas the corresponding chloro- and bromo-substituted analogues were restricted to BP3. A further series of eleven disubstituted analogues was also examined. All compounds displayed binding to FtsZ except for 1E36.

### Analogue screening reveals two novel binding sites on FtsZ

The soaking of FtsZ with analogues 1A21 and 1E37 revealed two previously unidentified binding sites (Fig 2). Analogue 1A21 was found to bind to the newly defined binding pocket 4 (BP4) (Fig 2 a-c), while 1E37 specifically engaged with binding pocket 5 (BP5) in the nucleotide-bound form of FtsZ (Fig 2d-f), establishing a hydrogen bond with Glu302. These findings highlight the capacity of tailored chemical modifications to not only modulate site-specific binding but also identify novel binding sites on FtsZ. In summary, analogues bind to five distinct binding sites on nucleotide-bound and nucleotide-free FtsZ. The majority of analogues bound to a single site, 22 analogues simultaneously bound to two sites, and only 10 analogues bound to all three major sites. The most promising site is BP2 with 51 analogues, followed by BP1 with 32 analogues. Twenty-one analogues bound to BP3, whereas only two analogues bound to BP4 and BP5.

The volumes of the binding sites were calculated on the ezCADD platform (Tao et al., 2019) using ezPocket with the fpocket2 program (Table 1). Based on the analysis of drug target pockets from marketed drugs and data from the PDB, druggable pocket volumes are considered to be ≥ 500 Å³ (Perola et al., 2012; Skolnick & Zhou, 2022). Analysing the relationship between virtual screening hit rates and pocket size, Song *et al*. found that volumes with higher hit rates were between 300–1000 Å³(Song et al., 2024), noting that both overly large and overly small pockets reduce hit rates. In addition to volume, depth, enclosure, percentage of charged residues, and hydrophobicity should also be considered (Perola et al., 2012). As two of the three sites were identical to the ones that also bound the coumarin analogue, previously named binding pocket 1 (BP1) and BP2, we retained those names and named the newly identified sites BP3, BP4 and BP5 (Fig 2g). Overlaying nucleotide-free FtsZ and its binding pocket with nucleotide-bound FtsZ showed that analogues binding to BP1, BP3 and BP4 did not have an equivalent binding site in the other FtsZ subunit. BP2 and BP5 are the exception as these two sites overlap when aligning nucleotide-free and nucleotide-bound FtsZ, albeit housing distinct analogues (Fig 2h).

**Table 1.** Calculated volumes of five binding sites on FtsZ. Volumes for BP1, BP2 and BP3 were calculated using the FtsZ-1A7 complex, for BP4 the FtsZ-1E32 complex was employed, and the volume for BP5 was calculated using the FtsZ-1E37 complex.

| **Binding site** | **X** | **Y** | **Z** | **Volume<br>(A<sup>3</sup>)** |
|---|---|---|---|---|
| BP1 | -23.3 | 18.4 | 26.6 | 1029.0 |
| BP2 | -57.1 | 1.5 | 16.2 | 658.9 |
| BP3 | -36.6 | 35.9 | 8.8 | 283.2 |
| BP4 | -40.2 | 25.5 | 17.8 | 1785.7 |
| BP5 | -65.8 | 18.0 | 21.5 | 1367.2 |

### The anomalous signal of bromine-containing analogues confirms the binding orientation of difficult-to-fit analogues

As all the tested analogues were elongated and the electron density for certain analogues was partially incomplete, we wanted to confirm the binding orientation of selected analogues by measuring the anomalous signal of those that contain bromine substituents. Among the 66 analogues that bound to FtsZ, eleven contained a bromine substituent. Diffraction data of those were collected at a wavelength of 0.9050 Å (13.700 keV), above the Br K-edge. Anomalous difference maps were used to localise the bromine atom and thereby define and verify ligand orientation. Eleven brominated analogues were re-measured for comparison. For example, the analogue with a substituent at the *para* position of the benzene ring (Fig 3a, analogue 1E3) tended to have a more elongated chemical structure, whereas the compound structure with a bromine atom substituted on the five-membered ring (Fig 3d, analogue 1E17) resulted in an electron density pattern that was roughly symmetrical, making it challenging to determine the orientation of the compound’s electron density. In addition, the lack of electron density (Fig 3h, analogue 1E13) increased the difficulty of fitting the compound into the electron density. The signal of eleven bromine-containing analogues from the collected data showed the bromine position in analogue electron density (Figs 3c,f,i), and by comparing those to the data measured previously at a wavelength of 0.9763 Å (12.7 keV) (Figs 3b,e,h) without taking the anomalous signal into account, the results confirmed the initial binding orientation of difficult-to-fit analogues. The complete dataset for all eleven bromine-containing analogues is summarised in Fig S1.

**Figure 3.**
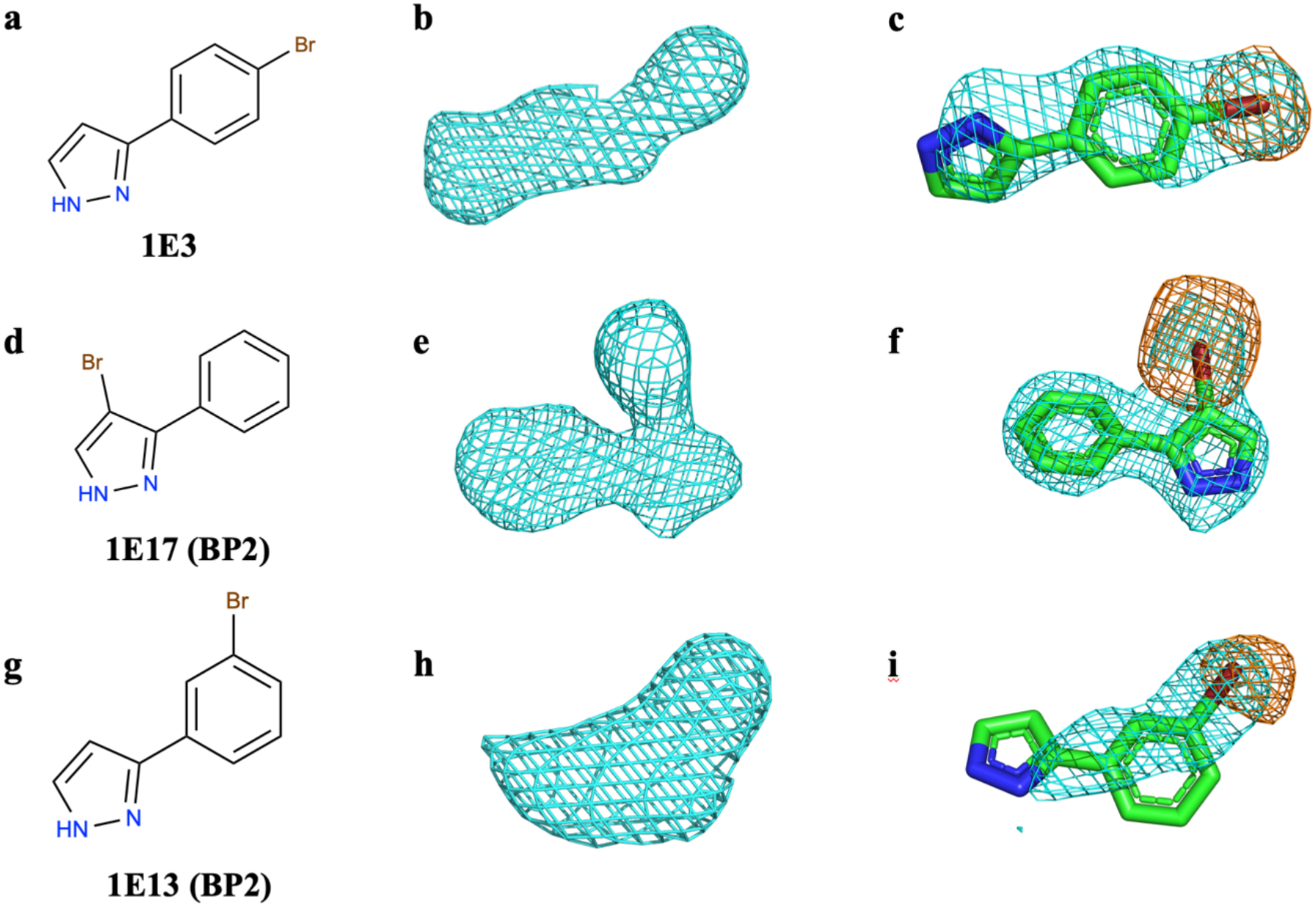
Selected examples of bromine containing analogues 1E3, 1E17 (BP2), 1E13 (BP2) and their electron density maps including the anomalous signal. Unattended Data Collection (UDC) was conducted at a wavelength of 0.9050 Å (13.700 keV), above the Br K-edge to maximise the anomalous signal. Ligand electron density 2mF_o_–DF_c_ is contoured at 1.0 σ (blue) and anomalous difference density for bromine is contoured at 5.0 σ (orange).

### Microscale thermophoresis (MST) as an orthogonal assay to estimate binding affinities

MST was used to measure the binding affinity of fragment hits and their analogues to FtsZ and to rank the analogues. Among the 66 compounds that exhibited binding to FtsZ, *K*_d_ values were successfully determined for 30 analogues, allowing the analogues to be ranked according to binding affinity within each scaffold series. Ten of these compounds had estimated *K*_d_ values exceeding 10 mM. For the remaining 36 analogues, the signal-to-noise ratio was below the acceptance threshold (<5.0), preventing reliable dose–response curve fitting, so their *K*_d_ values could not be estimated. Among the isoxazole analogues, only 1A3 exhibited an improved binding affinity, with a *K*_d_ value of 0.76 ± 0.38 mM. In contrast, the *K*_d_ of the original fragment hit could not be determined because the signal-to-noise ratio was too low (Table S3). For the analogues containing the 4-phenyl-1H-imidazole scaffold, several *K*_d_ values were determined, amongst the best being 0.66 ± 0.24 mM for 1B4 (Table S4). For the small group of 2-phenyl-1H-imidazole-containing analogues, the best was 1C10, with a *K*_d_ estimate of 6.85 ± 1.70 mM (Table S5), the least good improvement of all four scaffolds. For the largest group of analogues containing the pyrazole scaffold (Table S6) the best were 1E17 with a *K*_d_ of 0.28 ± 0.09 mM, and 1E37 with a *K*_d_ of 0.90 ± 0.35 mM, representing 44-fold and 14-fold improvements, compared to the initial hit, respectively. The calculated lipophilicity (cLogP), the number of hydrogen-bond donors (HBD) and acceptors (HBA), the polar surface area (tPSA) and analogue solubility (MolLogS) of those binding to FtsZ are also listed in the Supplementary Material, Tables S3 to S6.

### Right angle scattering data and effects of most potent analogues

Polymerisation and depolymerisation dynamics of FtsZ can be studied using right-angle light scattering experiments (White et al., 2000). FtsZ polymerisation was monitored after the addition of GTP, and the maximal increase in signal was used to quantify inhibition of FtsZ polymerisation by the compounds across a range of concentrations. Three compounds, 1E37, 1B4 and 1E17, were selected as they showed the strongest binding affinity to FtsZ. Due to interference with the assay, data measurements for compound 1E17 (*K*_d_ of 0.28 ± 0.09 mM) could not be processed. 1E37 (*K*_d_ = 0.896 ± 0.353 mM) produced concentration-dependent inhibition (Fig 4a), with complete suppression of polymerisation observed at a concentration of 4 mM. By contrast, 1B4 (estimated K_d_ = 0.663 ± 0.242 mM) altered both the amplitude and rate of FtsZ polymerisation (Fig 4b); at concentrations of 2 and 1 mM, polymerisation after GTP addition was slowed; at 0.5 mM, it reduced the maximal polymer level and also slowed depolymerisation, and at 0.25 mM, the maximal RALS signal was similar to the control, but the trace was multiphasic, with a slower terminal depolymerisation rate. In summary, the two selected analogues inhibited FtsZ polymerisation in a concentration-dependent manner, with less significant effects on FtsZ depolymerisation.

**Figure 4.**
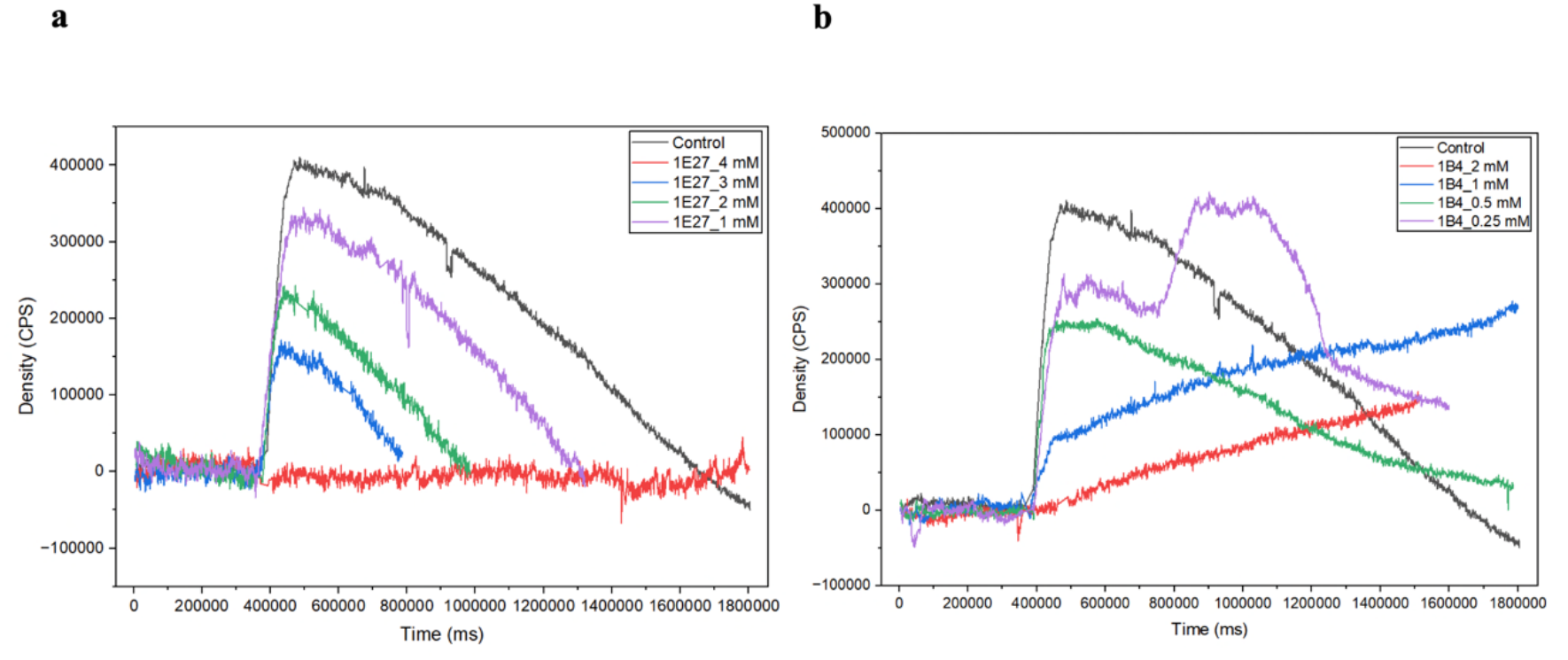
Inhibition of M. tuberculosis FtsZ polymerisation by two analogues. FtsZ at 10 μM was incubated with different concentrations of **a)** 1E37 and **b)** 1B4 and examined in right angle light scattering experiments. 0.1 mM GTP was added to initiate polymerisation of FtsZ.

Selected analogues show broad-spectrum activity against *M. tuberculosis* and *M. abscessus* as well as Gram-negative and Gram-positive bacteria.

Both 1B4 and 1E17 produced MICs of 1.15 mM against *M. abscessus*, whereas for *M. tuberculosis*, 1B4 was the more active agent with an MIC of 0.27 mM, compared to 0.57 mM for 1E17. These data suggest that *M. tuberculosis* may be more susceptible to these inhibitors in comparison to *M. abscessus*.

*E. coli* and *S. aureus* were selected as representatives of two different types of microorganisms, Gram-negative and Gram-positive, respectively, that have multi-drug-resistant variants of significant clinical importance. Of the three compounds chosen for evaluation, inhibitor 1B4 displayed the greatest potency against the two organisms with MICs of 0.12 and 0.25 mM for *S. aureus* and *E. coli*, respectively (Table 2). 1E17 was the next most potent agent, with MIC values of 1 mM for both organisms, whilst 1E37 exhibited reduced overall activity against *E. coli*. 1B4 represents a broad-spectrum agent active against both Gram-positive and Gram-negative organisms.

**Table 2.** Activities of FtsZ inhibitors against M. tuberculosis, M. abscessus, E. coli and S. aureus.

| **Organism** | **Minimum Inhibitory Concentration (mM)** |  |  |
|  | **1B4** | **1E17** | **1E37** |
|---|---|---|---|
| *E. coli* | 0.25 | 1<sup>*</sup> | >2 |
| *S. aureus* | 0.12 | 1<sup>*</sup> | 1<sup>*</sup> |
| *M. tuberculosis<sup>\*1</sup>* | 0.27 | 0.57 | n.d. |
| *M. abscessus<sup>\*2</sup>* | 1.15 | 1.15 | n.d. |

<sup>\*</sup>Growth reduced by > 80%. <sup>\*1</sup>Bedaquiline used as positive control: 0.06 µg/mL. <sup>\*2</sup> Bedaquiline used as positive control: 2.0 µg/mL.

Other anti-FtsZ compounds reported in the literature suffer from narrow-spectrum activities typically limited to Gram-positive bacteria such as *S. aureus*. This is due to differences in cell wall structure; Gram-negative bacteria have an additional outer membrane that can limit entry of agents into the cell. In addition, the decreased permeability can be exacerbated by drug efflux (via systems such as AcrAB-TolC), significantly affecting the activities for agents that otherwise have high potencies against Gram-positive organisms. Several agents including benzodioxane-benzamides (Suigo et al., 2023) and dacomitinib (Du et al., 2022) are affected in this way. Broad-spectrum FtsZ inhibitors such as benzofuroquinolinium derivatives (Zheng et al., 2018) have MIC activities ranging between 0.48–16.17 μM and 1.91–15.73 μM for *S. aureus* and *E. coli*, respectively.

### Comparison of M. tuberculosis FtsZ binding sites with the inhibitor binding site on *S. aureus* FtsZ

Potent inhibitors targeting *S. aureus* FtsZ have been developed previously. For example, the next-generation benzamide FtsZ inhibitor TXH9179 (Bryan et al., 2023) exhibits superior anti-staphylococcal activity compared with earlier-generation benzamides such as PC190723 (Tan et al., 2012) and TXA707 (Fujita et al., 2017), with a reduced frequency of resistance relative to TXA707. Nevertheless, spontaneous resistance still emerges through mutations in *FtsZ*, particularly at residue G196. *S. aureus* FtsZ exists in both open and closed conformations, exhibiting an open conformation in filaments and a closed conformation when a monomer is in solution. To date, structural analysis has identified a single inhibitor-binding pocket in *S. aureus* FtsZ (Fujita et al., 2017; Matsui et al., 2012; Tan et al., 2012), which is located between the C-terminal domain and helix H7. In the *S. aureus* complex (PDB entry 8HTB), TXH9179 binds to the open structure of the FtsZ-GDP complex. Since only the FtsZ-GDP binary complex exists in the asymmetric unit of *S. aureus* FtsZ, it cannot be determined whether the inhibitor analogue can also bind to the nucleotide-free *S. aureus* FtsZ. In our previous study (Alnami et al., 2021), we located BP2 in the nucleotide-free subunit of *M. tuberculosis* FtsZ. In this study, we found BP5 in the same location but with GDP-bound to FtsZ. When superimposing the *S. aureus* inhibitor TXH9179 with all five binding pockets in *M. tuberculosis* FtsZ, we observed that BP5 is located adjacent to TXH9179, although they do not overlap (Fig 5a). This proximity warrants further investigation, as analogues that bind to BP5/BP2 in *M. tuberculosis* FtsZ may also contribute to the formation of resistance.

**Figure 5.**
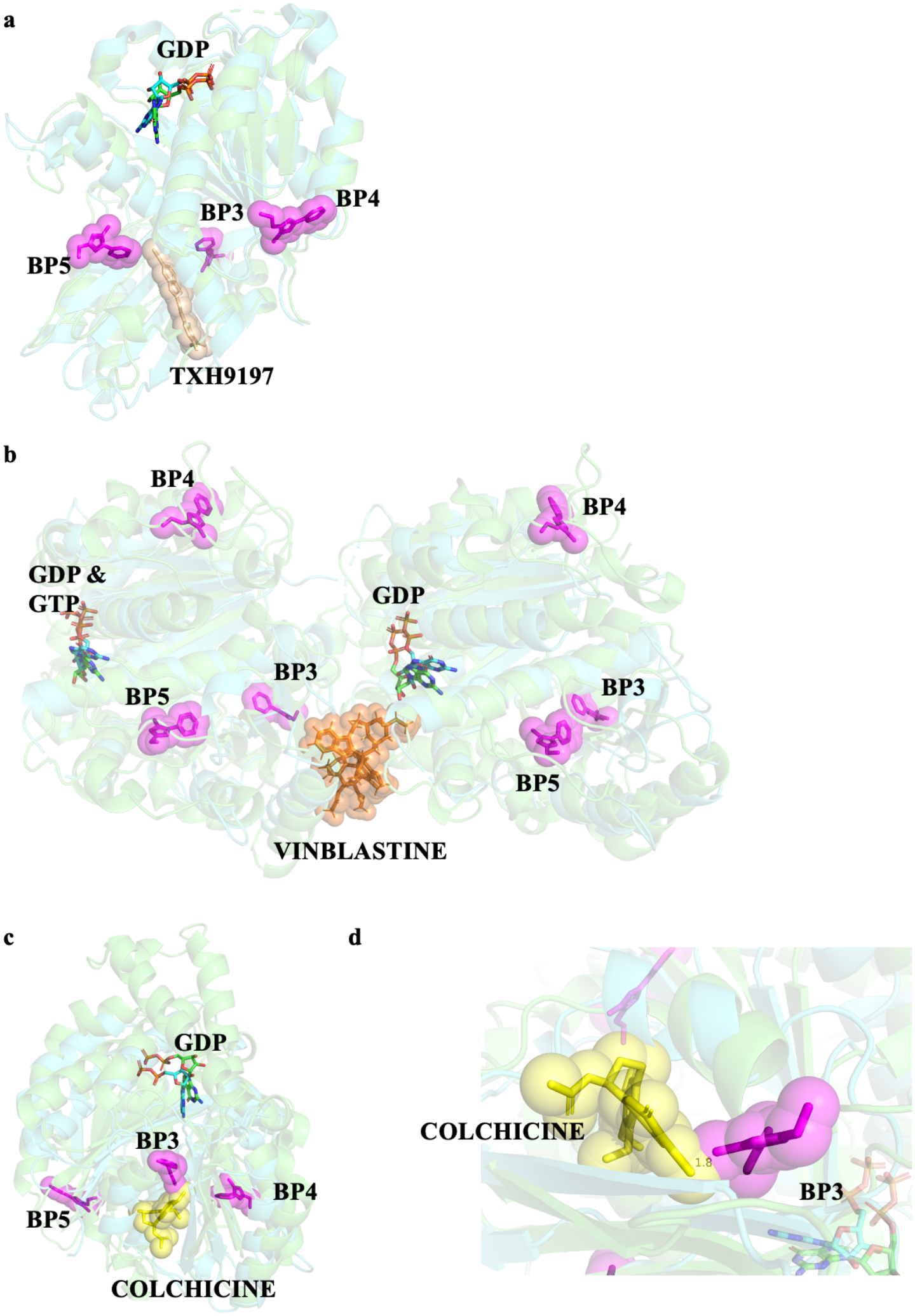
**a)** Comparison of five FtsZ binding sites in M. tuberculosis with the S. aureus ternary FtsZ-GDP-TXH9179 complex (PDB entry 8HTB). Binding sites BP3, BP4 and BP5 are in purple, and TXH9179 is shown in wheat. **b-d)** Comparison of five FtsZ-binding sites with those on tubulin in the presence of tubulin-targeting agents. **b)** Overlay of GDP-bound FtsZ with two tubulin subunits forming the vinblastine (PDB entry 5J2T, orange) binding pocket. **c)** Overlay of nucleotide-bound FtsZ showing binding sites BP1 to BP5 (purple) with the tubulin-colchicine (PDB entry 4O2B, shown in yellow) complex. **d)** Magnification of BP3 (purple) and colchicine binding sites (yellow).

### Superimposition of binding sites of M. tuberculosis FtsZ with drug binding sites on mammalian tubulin reveals conserved pockets

Bacterial FtsZ is the homologue of mammalian tubulin. Microtubule-targeting agents such as taxanes and vinca alkaloids are established chemotherapeutics used in the clinic and are classified as MT-stabilising or destabilising agents according to their in vitro effects on tubulin dynamics (Hwang et al., 2015; Wang et al., 2019). MT-stabilisers such as paclitaxel bind to MTs and enhance polymerisation (Hwang et al., 2015), whereas MT-destabilising agents, including colchicine and vinca alkaloids, favour MT depolymerisation. Notably, several paclitaxel analogues are potent inhibitors of M. tuberculosis FtsZ (Huang et al., 2006). Previous structural comparisons indicated that BP2 overlaps with the taxol site on tubulin (Alnami et al., 2021) and vinblastine (PDB entry 5J2T) (Prota et al., 2014). BP4 and BP5 do not overlap with the vinblastine site (Fig 5b), but BP3 lies adjacent to the colchicine site (Fig 5c), with an intermolecular separation of only 1.8 Å (Fig 5d). In summary, the taxol (Löwe et al., 2001) and colchicine binding pockets in mammalian tubulin are conserved in bacterial FtsZ, two homologous proteins that share structural similarity but not protein sequence similarity.

## Conclusion

Based on five structurally related bi-aryl fragment hits targeting *M. tuberculosis* FtsZ, we conducted a SAR-by-catalogue study combined with structure-based design. Of 104 commercially available analogues, 66 displayed binding to FtsZ, as observed by X-ray crystallography. The scaffolds we tested showed a remarkably high hit rate of 63.4%. In total, five binding pockets, BP1 to BP5, were identified in nucleotide-free or GDP-bound FtsZ. Binding affinities measured by MST improved during the SAR-by-catalogue process, achieving *K*_d_ values of ∼300 µM. Given the low molecular weight of these fragment analogues, these chemotypes provide scope for fragment growing and merging. The best analogues inhibited FtsZ polymerisation, either lowering the amplitude or slowing the apparent rate. The best analogues also inhibited bacterial growth not only in antimycobacterial assays of *M. tuberculosis* and *M. abscessus* but also in representative Gram-positive and Gram-negative species such as *S. aureus* and *E. coli*. To date, antibacterial activity has been confirmed for only two of the 66 FtsZ-binding analogues identified, and further work will be needed to extend this profiling across the wider analogue series and to progress the most promising chemotypes towards lead compounds. We have therefore established a pipeline including structural, biophysical, functional, biochemical and bacterial studies/analyses for the development of FtsZ-targeting inhibitors. Overall, this SAR-by-catalogue effort delivered multiple validated binding pockets and a set of low molecular weight, structure-anchored binders that are well suited for structure-based design of inhibitors of *M. tuberculosis* FtsZ and may inform broader-spectrum antibacterial discovery.

## Data Availability

The structures of 71 FtsZ-analogue complexes have been deposited in the PDB under the following PDB entries: 1A1 (34CN), 1A2 (34CS), 1A3 (34DK), 1A4 (34FY), 1A5 (34GZ), 1A7 (34GK), 1A8 (34GL), 1A9 (34HB), 1A16 (34HE), 1A17 (34QM), 1A18 (34KM), 1A21 (34QN), 1B2 (34KN), 1B4 (34KO), 1B5 (34KP), 1B6 (34KQ), 1B7 (34KR), 1B8 (34KS), 1B9 (34KT), 1B10 (34KU), 1B12 (34KV), 1B13 (34LB), 1B14 (34LC), 1B16 (34LV), 1B17 (34LW), 1C1 (34LY), 1C2 (34LZ), 1C5 (34MC), 1C9 (34MD), 1C10 (34MX), 1C14 (34MY), 1E1 (34MZ), 1E2 (34NA), 1E3 (34NB), 1E5 (34NH), 1E6 (34NI), 1E10 (34NJ), 1E11 (34NK), 1E12 (34NL), 1E13 (34NM), 1E14 (34NP), 1E15 (34NR), 1E16 (34NS), 1E17 (34NT), 1E18 (34NU), 1E19 (34NV), 1E20 (34NW), 1E21 (34NX), 1E22 (34NY), 1E23 (34NZ), 1E24 (34ON), 1E25 (34OO), 1E27 (34OR), 1E28 (34OS), 1E29 (34OT), 1E30 (34OU), 1E31 (34OV), 1E32 (34OX), 1E33 (34OY), 1E34 (34QE), 1E35 (34QF), 1E37 (34QL), 1E38 (34QG), 1E39 (34QI), 1E40 (34QJ), 1E41 (34QK), Frag 1A (50UJ), Frag 1B (50UL), Frag 1C (34TP), Frag 1D (50UG), Frag 1E (50UI).

## Acknowledgements

We are grateful to PharmAlliance for initial seed funding and the Faculty of Pharmacy, King Abdulaziz University for funding Aisha Alnami’s work. We are also grateful to the MRC for grant MR/Z503757/1. We thank Diamond Light Source for providing access to beamlines I04 and I03, and the European Synchrotron Radiation Facility, which contributed to the results.

## Abbreviations

AMR: Antimicrobial Resistance
CFU: Colony Forming units
DLS: Diamond Light Source
DMSO: Dimethylsulfoxide
E. coli: Escherichia coli
ESRF: European Synchrotron Radiation Facility
FDA: Food and Drug Administration
FtsZ: Filamenting temperature-sensitive mutant Z
GDP: Guanosine diphosphate
GTP: Guanosine-5’-triphosphate
HEPES: N-2-hydroxyethylpiperazine-N-2-ethane sulfonic acid
MDR-TB: Multidrug-Resistant Tuberculosis
MES: 2-(N-morpholino) ethane sulfonic acid
NMR: Nuclear magnetic resonance
MR: Molecular replacement
M. tuberculosis: Mycobacterium tuberculosis
PDB: Protein Data Bank
PEG 4000: Polyethylene glycol 4000
SAR: Structure-Activity Relationship
S. aureus: Staphylococcus aureus
TB: Tuberculosis
UDC: Unattended Data Collection
WHO: World Health Organization
XDR-TB: Extensively Drug-Resistant Tuberculosis.

