## Supplemental Material for "Fragment-to-lead expansion of FtsZ-binding hits reveals five druggable pockets and broad-spectrum antibacterial analogues"

To whom correspondence should be addressed: f.kozielski@ucl.ac.uk

**Table S1.** Commercially available benzene analogues linked to a five-membered heterocyclic ring. Their names, purchase ID, MW, purity and chemical structures are shown, together with whether they bind to FtsZ.

| **No** | **Name** | **Molport or Enamine Purchase ID** | **MW [Da]** | Purity [%] | **Chemical structure** | **Binding to FtsZ?** |
| --- | --- | --- | --- | --- | --- | --- |
| 1 | 1A1 | *EN300-45093* | 174.2 | 95 | 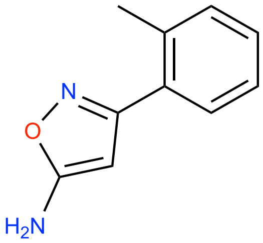  | Yes |
| 2 | 1A2 | *EN300-69053* | 239.1 | 95 | 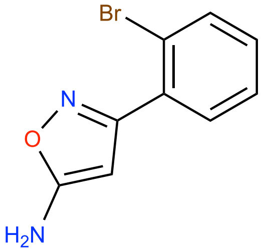  | Yes |
| 3 | 1A3 | *EN300-85099* | 194.6 | 95 | 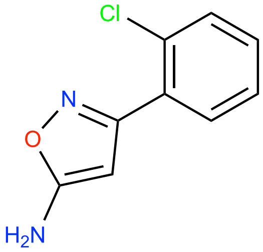  | Yes |
| 4 | 1A4 | *Molport-004-411-110* | 190.2 | 97 | 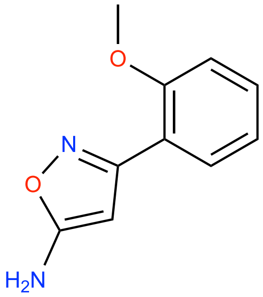  | Yes |
| 5 | 1A5 | *EN300-61167* | 178.2 | 95 | 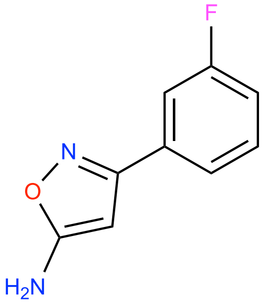  | Yes |

| **No** | **Name** | **Molport or Enamine Purchase ID** | **MW [Da]** | Purity [%] | **Chemical structure** | **Binding to FtsZ?** |
| --- | --- | --- | --- | --- | --- | --- |
| 6 | 1A6 | *Molport-001-758-128* | 239.1 | 97 | 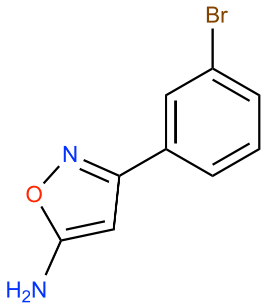<br> | No |
| 7 | 1A7 | *Molport-000-149-291* | 178.2 | 98 | 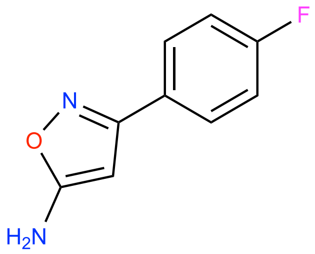<br> | Yes |
| 8 | 1A8 | *Molport-000-679-784* | 194.6 | 97 | 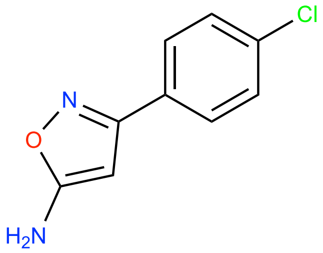<br> | Yes |
| 9 | 1A9 | *EN300-1073090* | 239.1 | 95 | 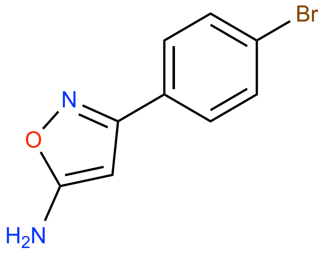<br> | Yes |
| 10 | 1A10 | *Molport-000-149-353* | 174.2 | 98 | 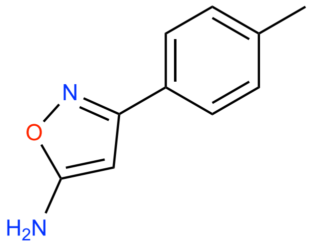<br> | No |
| 11 | 1A11 | *EN300-68641* | 188.2 | 95 | 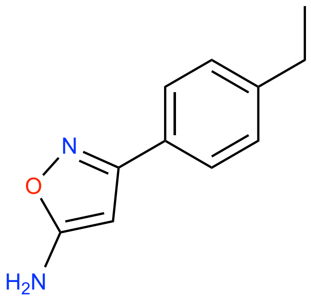<br> | No |

| **No** | **Name** | **Molport or Enamine Purchase ID** | **MW [Da]** | Purity [%] | **Chemical structure** | **Binding to FtsZ?** |
| --- | --- | --- | --- | --- | --- | --- |
| 12 | 1A12 | *EN300-69948* | 202.3 | 95 | 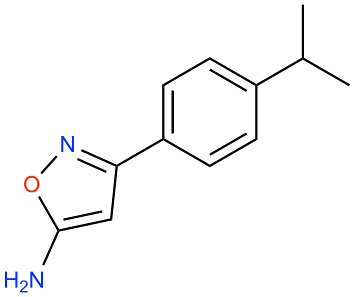 | No |
| 13 | 1A13 | *EN300-1826586* | 176.2 | 95 | 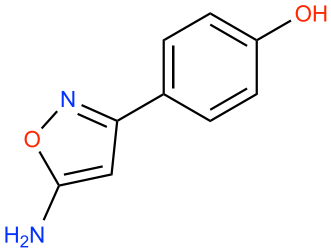 | No |
| 14 | 1A14 | *Molport-003-355-924* | 190.2 | 95 | 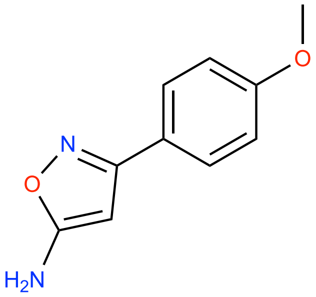 | No |
| 15 | 1A15 | *Molport-003-957-244* | 228.2 | 97 | 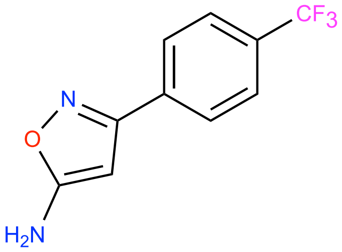 | No |
| 16 | 1A16 | *Molport-000-499-580* | 174.2 | 95 | 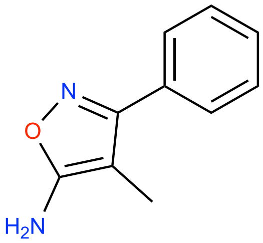 | Yes |
| 17 | 1A17 | *Molport-020-169-697* | 195.6 | 97 | 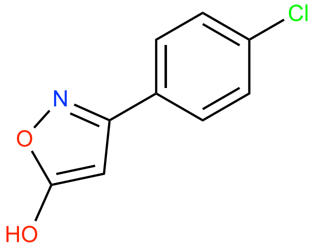 | Yes |

| **No** | **Name** | **Molport or Enamine Purchase ID** | **MW [Da]** | Purity [%] | **Chemical structure** | **Binding to FtsZ?** |
| --- | --- | --- | --- | --- | --- | --- |
| 18 | 1A18 | *Molport-002-344-716* | 209.6 | 95 | 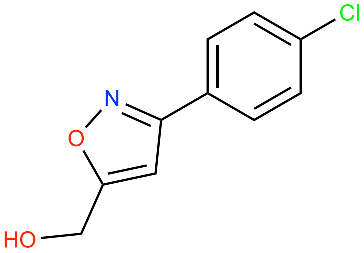  | Yes |
| 19 | 1A19 | *Molport-027-355-441* | 214.1 | 95 | 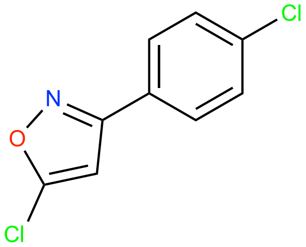  | No |
| 20 | 1A20 | *Molport-002-345-130* | 228.1 | 95 | 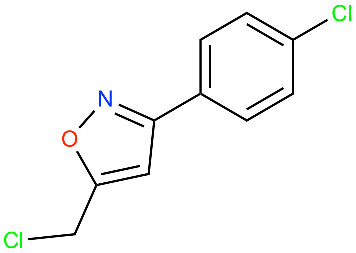  | No |
| 21 | 1A21 | *Molport-002-345-175* | 208.7 | 95 | 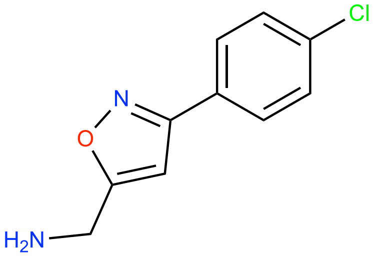  | Yes |
| 22 | 1A22 | *Molport-002-763-444* | 290.1 | >90 | 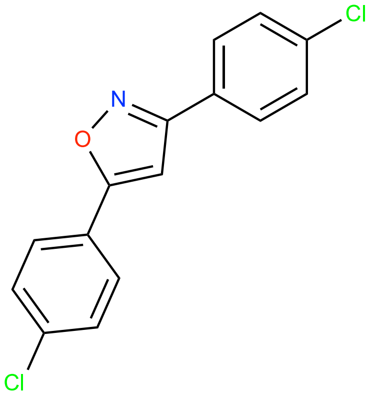  | No |

| **No** | **Name** | **Molport or Enamine Purchase ID** | **MW [Da]** | Purity [%] | **Chemical structure** | **Binding to FtsZ?** |
| --- | --- | --- | --- | --- | --- | --- |
| 23 | 1A23 | *Molport-047-152-526* | 248.7 | 97 | 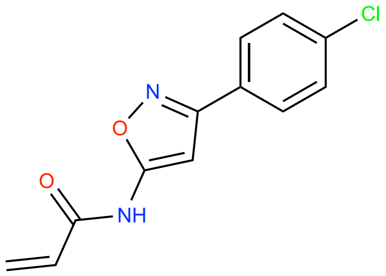  | No |
| 24 | 1A24 | *Molport-008-441-553* | 266.7 | 95 | 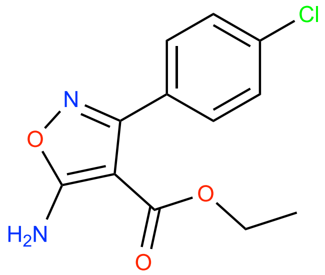  | No |
| 25 | 1B1 | *EN300-256466* | 169.2 | 95 | 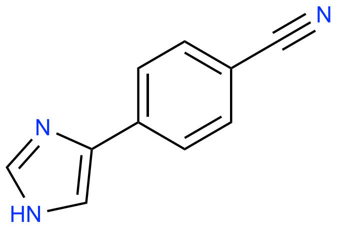  | No |
| 26 | 1B2 | *EN300-134968* | 178.6 | 95 | 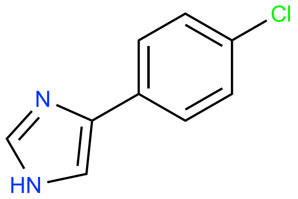  | Yes |
| 27 | 1B3 | *EN300-195225* | 174.2 | 95 | 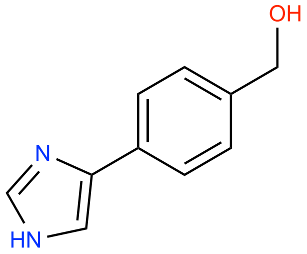  | No |
| 28 | 1B4 | *Molport-003-841-153* | 223.1 | 95 | 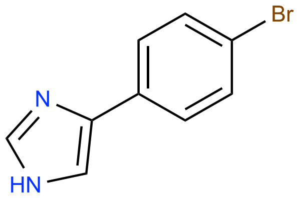  | Yes |

| **No** | **Name** | **Molport or Enamine Purchase ID** | **MW [Da]** | Purity [%] | **Chemical structure** | **Binding to FtsZ?** |
| --- | --- | --- | --- | --- | --- | --- |
| 29 | 1B5 | *Molport-001-908-687* | 159.2 | 95 | 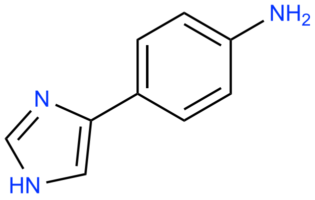  | Yes |
| 30 | 1B6 | *Molport-002-541-638* | 162.2 | 97 | 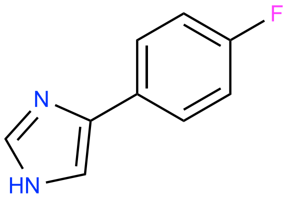  | Yes |
| 31 | 1B7 | *EN300-1838571* | 158.2 | 95 | 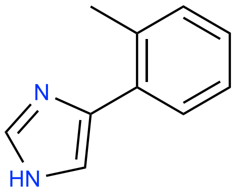  | Yes |
| 32 | 1B8 | *Molport-019-938-292* | 223.1 | 95 | 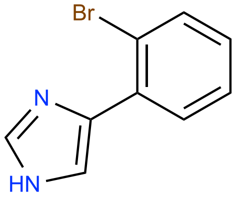  | Yes |
| 33 | 1B9 | *Molport-022-151-536* | 160.2 | 97 | 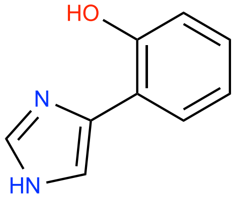  | Yes |
| 34 | 1B10 | *Molport-005-755-346* | 176.2 | 95 | 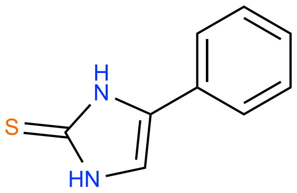  | Yes |
| 35 | 1B11 | *Molport-001-789-635* | 160.2 | 98 | 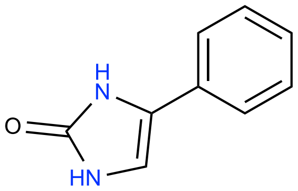  | No |
| 36 | 1B12 | *Molport-003-811-587* | 158.2 | 98 | 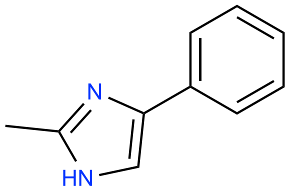  | Yes |

| **No** | **Name** | **Molport or Enamine Purchase ID** | **MW [Da]** | Purity [%] | **Chemical structure** | **Binding to FtsZ?** |
| --- | --- | --- | --- | --- | --- | --- |
| 37 | 1B13 | *Molport-008-326-831* | 173.2 | 95 | 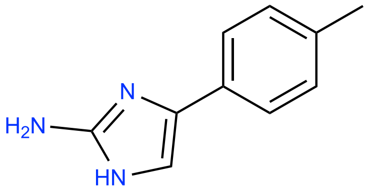  | Yes |
| 38 | 1B14 | *Molport-022-570-224* | 173.2 | 96 | 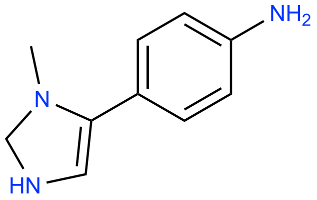  | Yes |
| 39 | 1B15 | *Molport-000-559-745* | 220.3 | 98 | 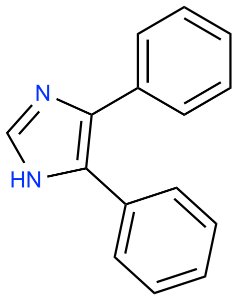  | No |
| 40 | 1B16 | *EN300-126036* | 159.2 | 95 | 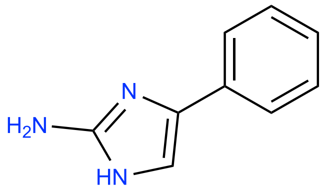  | Yes |
| 41 | 1B17 | *Molport-000-006-226* | 220.3 | 99 | 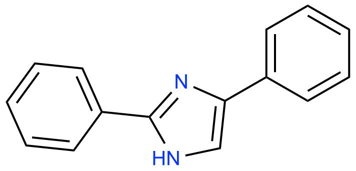  | Yes |
| 42 | 1B18 | *Molport-046-775-255* | 378.1 | 90 | 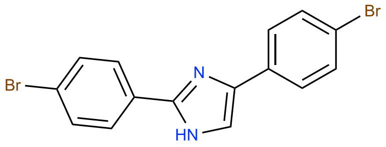  | No |
| 43 | 1C1 | *EN300-7388779* | 223.1 | 95 | 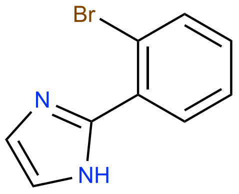  | Yes |

| **No** | **Name** | **Molport or Enamine Purchase ID** | **MW [Da]** | Purity [%] | **Chemical structure** | **Binding to FtsZ?** |
| --- | --- | --- | --- | --- | --- | --- |
| 44 | 1C2 | *Molport-008-645-398* | 178.6 | 97 | 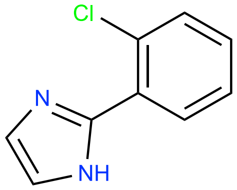<br> | Yes |
| 45 | 1C3 | *EN300-95859* | 159.2 | 95 | 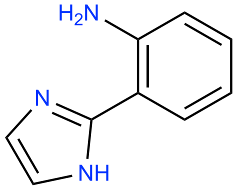<br> | No |
| 46 | 1C4 | *Molport-022-369-218* | 160.2 | 95 | 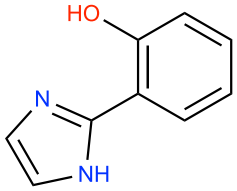<br> | No |
| 47 | 1C5 | *Molport-006-013-752* | 159.2 | 95 | 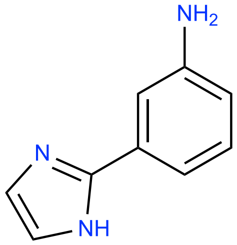<br> | Yes |
| 48 | 1C6 | *Molport-035-677-551* | 169.2 | 97 | 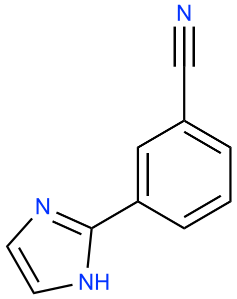<br> | No |
| 49 | 1C7 | *EN300-74995* | 212.2 | 95 | 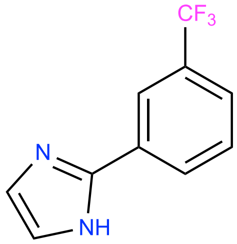<br> | No |
| 50 | 1C8 | *Molport-008-658-697* | 223.1 | 98 | 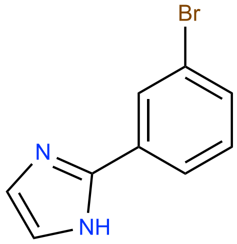<br> | No |

| **No** | **Name** | **Molport or Enamine Purchase ID** | **MW [Da]** | Purity [%] | **Chemical structure** | **Binding to FtsZ?** |
| --- | --- | --- | --- | --- | --- | --- |
| 51 | 1C9 | *Molport-008-644-202* | 162.2 | 95 | 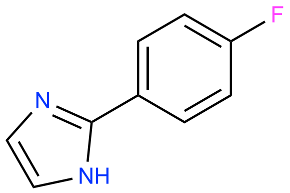  | Yes |
| 52 | 1C10 | *Molport-008-645-400* | 178.6 | 96 | 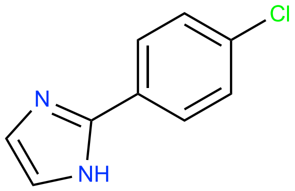  | Yes |
| 53 | 1C11 | *Molport-008-266-546* | 223.1 | 95 | 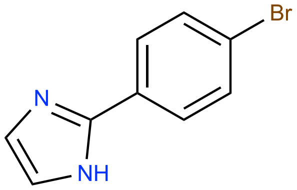  | No |
| 54 | 1C12 | *Molport-009-083-670* | 160.2 | 95 | 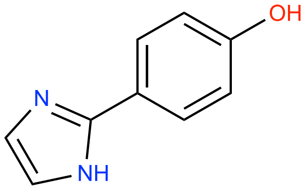  | No |
| 55 | 1C13 | *Molport-019-996-182* | 212.2 | 95 | 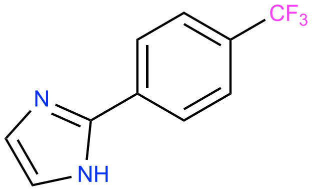  | No |
| 56 | 1C14 | *Molport-002-970-006* | 158.2 | 95 | 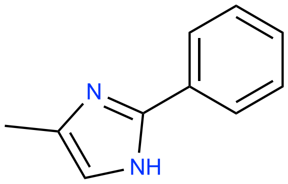  | Yes |
| 57 | 1D1 | *EN300-34129* | 161.2 | 95 | 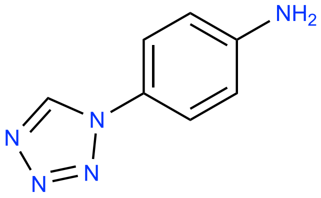  | No |
| 58 | 1D2 | *EN300-39795* | 225.0 | 95 | 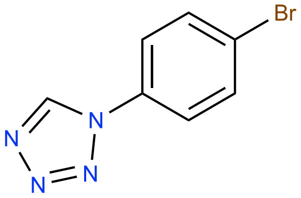  | No |

| **No** | **Name** | **Molport or Enamine Purchase ID** | **MW [Da]** | Purity [%] | **Chemical structure** | **Binding to FtsZ?** |
| --- | --- | --- | --- | --- | --- | --- |
| 59 | 1D3 | *EN300-06032* | 162.1 | 95 | 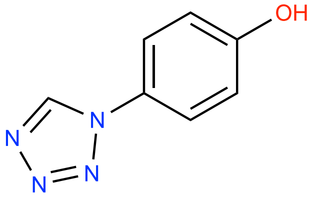  | No |
| 60 | 1D4 | *EN300-39768* | 161.2 | 95 | 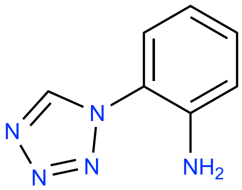  | No |
| 61 | 1D5 | *EN300-249818* | 180.6 | 95 | 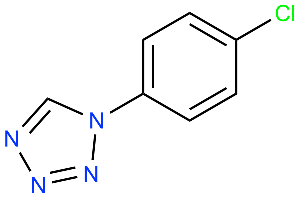  | No |
| 62 | 1D6 | *EN300-34289* | 161.2 | 95 | 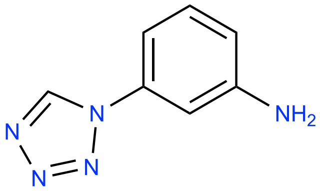  | No |
| 63 | 1D7 | *EN300-19562* | 180.6 | 95 | 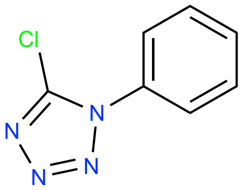  | No |
| 64 | 1E1 | *Molport-000-155-907* | 162.2 | 98 | 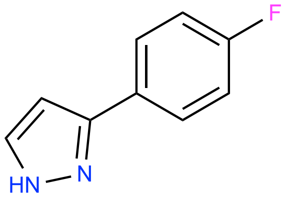  | Yes |
| 65 | 1E2 | *EN300-302460* | 178.6 | 95 | 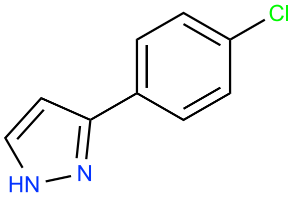  | Yes |
| 66 | 1E3 | *EN300-110534* | 223.1 | 95 | 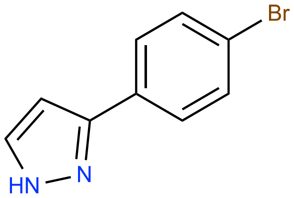  | Yes |

| **No** | **Name** | **Molport or Enamine Purchase ID** | **MW [Da]** | Purity [%] | **Chemical structure** | **Binding to FtsZ?** |
| --- | --- | --- | --- | --- | --- | --- |
| 67 | 1E4 | *Z1269127795* | 270.1 | 95 | 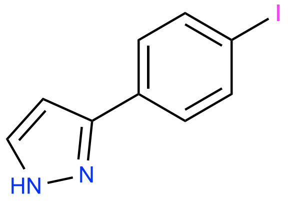  | No |
| 68 | 1E5 | *Molport-000-160-772* | 158.2 | 98 | 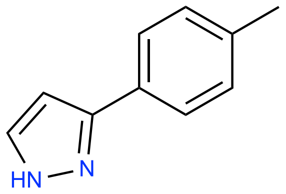  | Yes |
| 69 | 1E6 | *EN300-55033* | 159.2 | 95 | 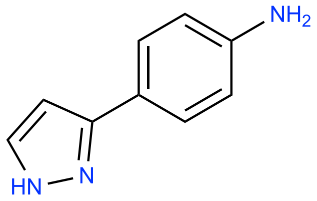  | Yes |
| 70 | 1E7 | *EN300-37180* | 169.2 | 95 | 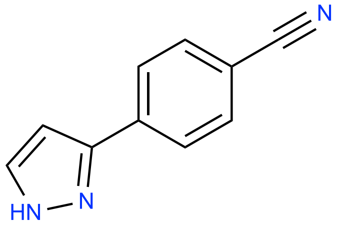  | No |
| 71 | 1E8 | *Molport-019-871-611* | 160.2 | 97 | 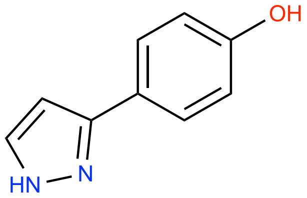  | No |
| 72 | 1E9 | *Molport-001-835-281* | 174.2 | 98 | 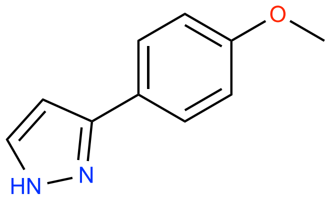  | No |
| 73 | 1E10 | *Molport-013-691-953* | 158.2 | 98 | 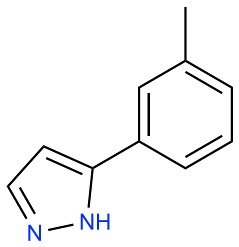  | Yes |

| **No** | **Name** | **Molport or Enamine Purchase ID** | **MW [Da]** | Purity [%] | **Chemical structure** | **Binding to FtsZ?** |
|---|---|---|---|---|---|---|
| 74 | 1E11 | *EN300-33524* | 159.2 | 95 | 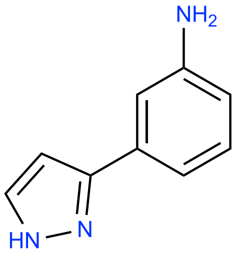  | Yes |
| 75 | 1E12 | *Molport-000-877-677* | 174.2 | 95 | 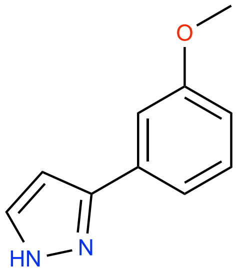  | Yes |
| 76 | 1E13 | *Molport-001-756-365* | 223.1 | 95 | 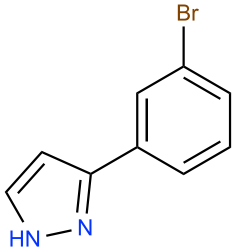  | Yes |
| 77 | 1E14 | *Molport-001-759-177* | 178.8 | 95 | 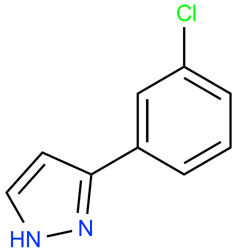  | Yes |
| 78 | 1E15 | *Molport-019-871-610* | 160.2 | 95 | 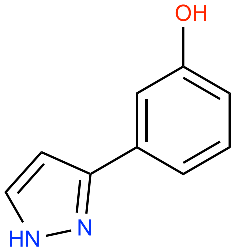  | Yes |
| 79 | 1E16 | *EN300-1860159* | 159.2 | 95 | 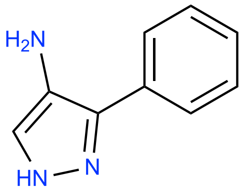  | Yes |

| **No** | **Name** | **Molport or Enamine Purchase ID** | **MW [Da]** | Purity [%] | **Chemical structure** | **Binding to FtsZ?** |
|---|---|---|---|---|---|---|
| 80 | 1E17 | *EN300-312755* | 223.1 | 95 | 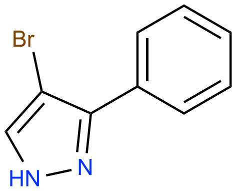 | Yes |
| 81 | 1E18 | *Molport-001-794-766* | 158.2 | 95 | 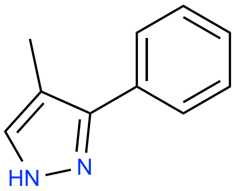 | Yes |
| 82 | 1E19 | *Z1862021504* | 162.2 | 95 | 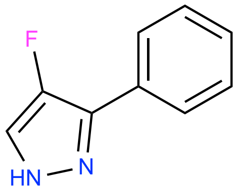 | Yes |
| 83 | 1E20 | *Z4464308114* | 160.2 | 95 | 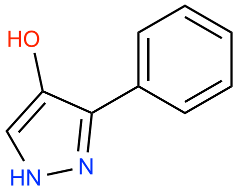 | Yes |
| 84 | 1E21 | *Z4462131678* | 220.3 | 99 | 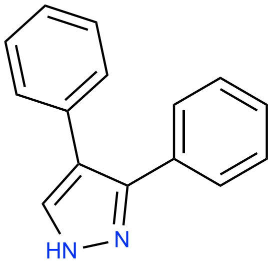 | Yes |
| 85 | 1E22 | *Molport-001-791-113* | 158.2 | 95 | 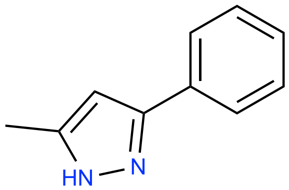 | Yes |
| 86 | 1E23 | *Z56953033* | 159.2 | 95 | 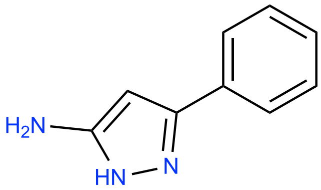 | Yes |

| **No** | **Name** | **Molport or Enamine Purchase ID** | **MW [Da]** | Purity [%] | **Chemical structure** | **Binding to FtsZ?** |
|---|---|---|---|---|---|---|
| 87 | 1E24 | *Z1255422147* | 178.6 | 96 | 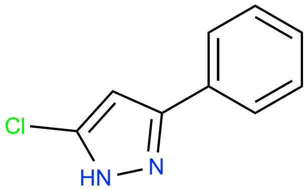  | Yes |
| 88 | 1E25 | *Z8853172236* | 223.1 | 95 | 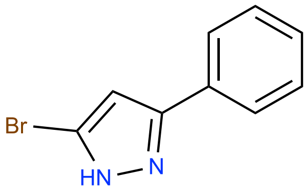  | Yes |
| 89 | 1E26 | *Molport-001-779-842* | 220.3 | 98 | 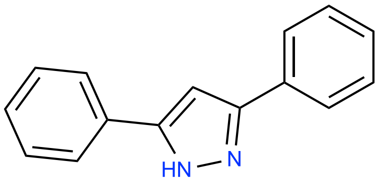  | No |
| 90 | 1E27 | *EN300-27689257* | 194.7 | 95 | 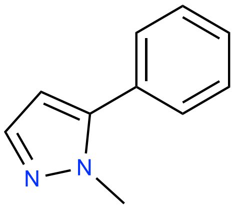  | Yes |
| 91 | 1E28 | *Z1255487842* | 158.2 | 95 | 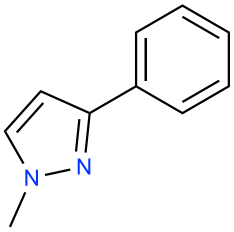  | Yes |
| 92 | 1E29 | *Z1269227319* | 237.1 | 97 | 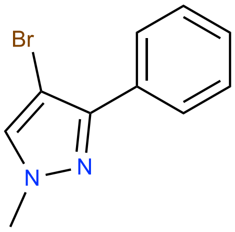  | Yes |
| 93 | 1E30 | *Z815438362* | 241.1 | 95 | 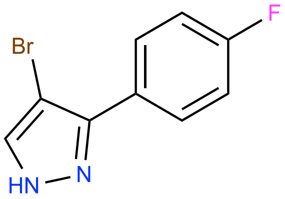  | Yes |

| **No** | **Name** | **Molport or Enamine Purchase ID** | **MW [Da]** | Purity [%] | **Chemical structure** | **Binding to FtsZ?** |
|---|---|---|---|---|---|---|
| 94 | 1E31 | *CC46509*<br>*Fragment library* | 188.2 | >95 | 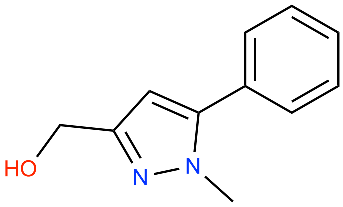<br> | Yes |
| 95 | 1E32 | *CC46646*<br>*Fragment library* | 201.3 | >95 | 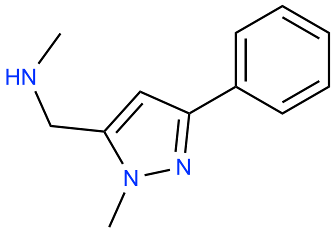<br> | Yes |
| 96 | 1E33 | *KM01548*<br>*Fragment library* | 193.6 | >95 | 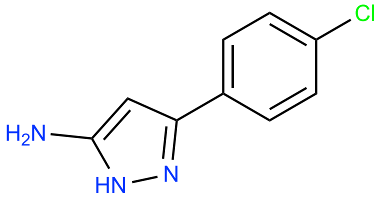<br> | Yes |
| 97 | 1E34 | *CC60513*<br>*Fragment library* | 187.2 | >95 | 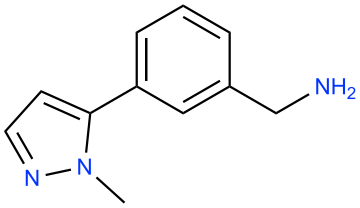<br> | Yes |
| 98 | 1E35 | *CC60614*<br>*Fragment library* | 173.2 | >95 | 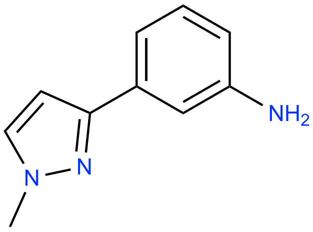<br> | Yes |
| 99 | 1E36 | *CC62109*<br>*Fragment library* | 256.2 | >95 | 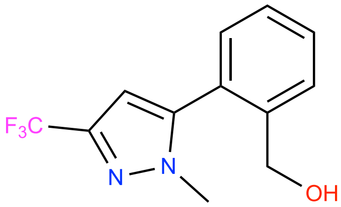<br> | No |
| 100 | 1E37 | *CC46513*<br>*Fragment library* | 187.2 | >95 | 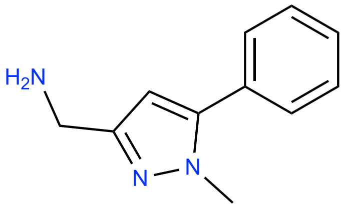<br> | Yes |

| **No** | **Name** | **Molport or Enamine Purchase ID** | **MW [Da]** | Purity [%] | **Chemical structure** | **Binding to FtsZ?** |
| --- | --- | --- | --- | --- | --- | --- |
| 101 | 1E38 | *CC46609*<br>*Fragment library* | 188.2 | >95 | 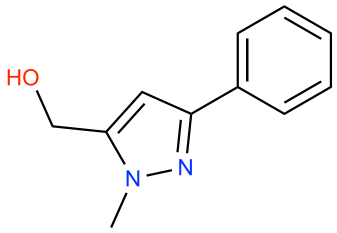<br> | Yes |
| 102 | 1E39 | BTB06198<br>*Fragment library* | 236.3 | >95 | 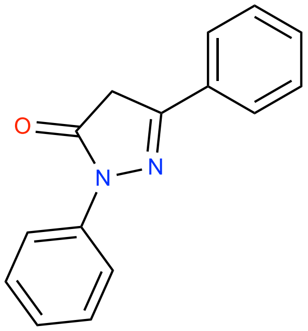<br> | Yes |
| 103 | 1E40 | GK01607<br>*Fragment library* | 208.3 | >95 | 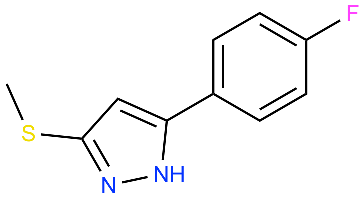<br> | Yes |
| 104 | 1E41 | *Molport-035-912-718* | 270.7 | 90 | 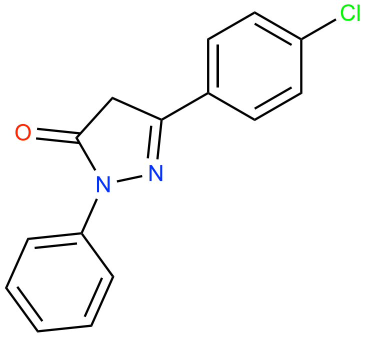<br> | Yes |

**Table S3.** Summary of isoxazole-containing analogues binding to FtsZ, showing their names, SMILES and chemical structures, resolution and $R_{free}$ values, the number and location of binding sites, and their calculated initial drug-like properties.

| Name | Chemical structure /<br>SMILES | Resolution<br>[Å] /<br>$R_{free}$ [%] | No of<br>binding<br>sites? | Binding site? | | | MST<br>$K_d$ [mM] | cLogP<br>[Mol] | HBA/HBD<br>[No] | tPSA<br>[$Å^2$] | MolLogS<br>[Log(moles/L)]<br>S[mg/L] |
|---|---|---|---|---|---|---|---|---|---|---|---|
| | | | | **BP1** | **BP2** | **BP3** | | | | | |
| Original<br>hit | 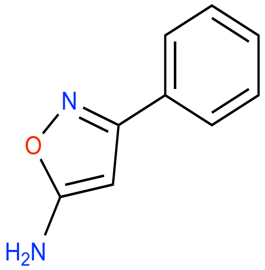<br><br>NC1=CC(C2=CC=CC=C2)=NO1 | 2.30 /<br>24.2 | 1 | | ✓ | | S/N too low<br>(2.6) | 0.992 | 2/2 | 47.61 | -1.98<br>1673.8 |
| 1A1 | 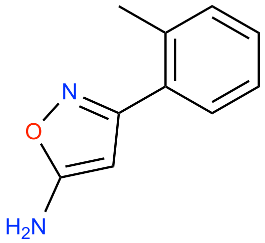<br><br>CC1=CC=CC=C1C2=NOC(=C2)N | 2.25 /<br>21.6 | 1 | ✓ | | | S/N too low<br>(4.3) | 1.191 | 2/2 | 47.61 | -2.55<br>493.76 |

| Name | Chemical structure / SMILES | Resolution [Å] / $R_{free}$ [%] | No of binding sites? | Binding site? | | | MST $K_d$ [mM] | cLogP [Mol] | HBA/HBD [No] | tPSA [$Å^2$] | MolLogS [Log(moles/L)] S[mg/L] |
| --- | --- | --- | --- | --- | --- | --- | --- | --- | --- | --- | --- |
| | | | | **BP1** | **BP2** | **BP3** | | | | | |
| 1A2 | 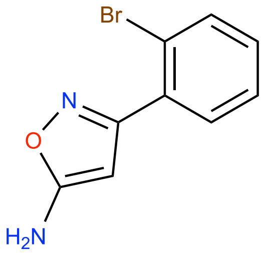<br><br>C1=CC=C(C(=C1)C2=NOC(=C2)N)Br | 2.2 /<br>24.4 | 1 | | ✓ | | S/N too low (2.0) | 1.555 | 2/2 | 47.61 | -2.75<br>420.95 |
| 1A3 | 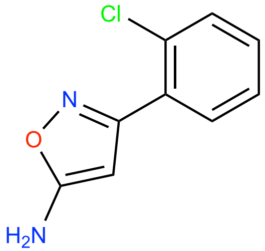<br><br>C1=CC=C(C(=C1)C2=NOC(=C2)N)Cl | 2.25 /<br>23.0 | 2 | ✓ | ✓ | | 0.76 ± 0.38 | 1.455 | 2/2 | 47.61 | -3.27<br>104.49 |
| 1A4 | 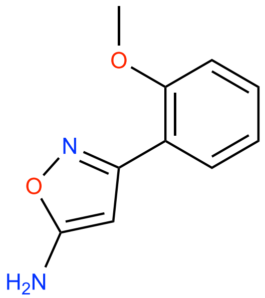<br><br>NC1=CC(C2=C(OC)C=CC=C2)=NO1 | 2.11 /<br>24.4 | 1 | ✓ | | | No binding detected | 0.351 | 3/2 | 56.84 | -2.09<br>1557.48 |

| Name | Chemical structure / SMILES | Resolution [Å] / $R_{free}$ [%] | No of binding sites? | Binding site? | | | MST $K_d$ [mM] | cLogP [Mol] | HBA/HBD [No] | tPSA [$Å^2$] | MolLogS [Log(moles/L)] S[mg/L] |
| --- | --- | --- | --- | --- | --- | --- | --- | --- | --- | --- | --- |
| | | | | **BP1** | **BP2** | **BP3** | | | | | |
| 1A5 | 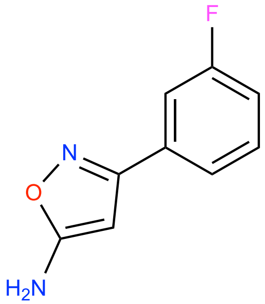<br><br>C1=CC(=CC(=C1)F)C2=NOC(=C2)N | 2.09 / 23.4 | 2 | ✓ | ✓ | | Dose–response curve fitting failed | 1.135 | 2/2 | 47.61 | -2.03<br>1655.55 |
| 1A7 | 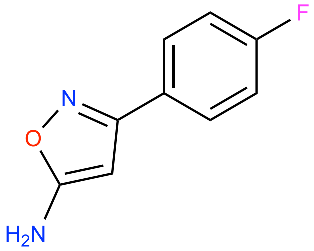<br><br>C1=CC(=CC=C1C2=NOC(=C2)N)F | 2.18 / 24.4 | 3 | ✓ | ✓ | ✓ | S/N too low (0.7) | 1.135 | 2/2 | 47.61 | -2.40<br>700.78 |
| 1A8 | 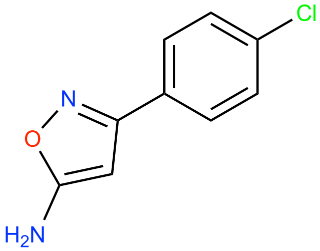<br><br>C1=CC(=CC=C1C2=NOC(=C2)N)Cl | 2.27 / 24.4 | 1 | | ✓ | | > 10 mM | 1.705 | 2/2 | 47.61 | -3.05<br>173.48 |

| Name | Chemical structure / SMILES | Resolution [Å] / $R_{free}$ [%] | No of binding sites? | Binding site? | | | MST $K_d$ [mM] | cLogP [Mol] | HBA/HBD [No] | tPSA [$Å^2$] | MolLogS [Log(moles/L)] S[mg/L] |
| --- | --- | --- | --- | --- | --- | --- | --- | --- | --- | --- | --- |
| | | | | **BP1** | **BP2** | **BP3** | | | | | |
| 1A9 | 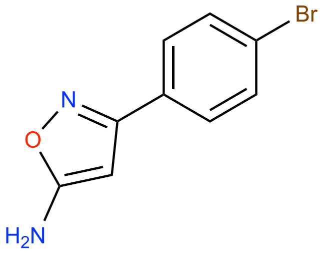<br><br>C1=CC(=CC=C1C2=NOC(=C2)N)Br | 1.86 / 22.2 | 1 | | ✓ | | S/N too low (2.4) | 1.855 | 2/2 | 47.61 | -3.21<br>147.85 |
| 1A16 | 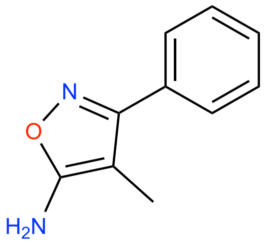<br><br>CC1=C(ON=C1C2=CC=CC=C2)N | 1.83 / 22.0 | 3 | ✓ | ✓ | ✓ | No binding detected | 0.911 | 2/2 | 47.61 | -1.75<br>3070.98 |
| 1A17 | 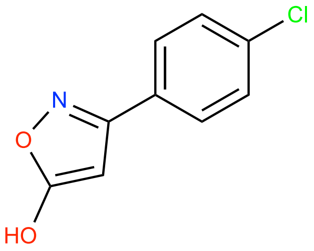<br><br>OC1=CC(C2=CC=C(Cl)C=C2)=NO1 | 1.79 / 21.0 | 1 | | ✓ | | Dose–response curve fitting failed | 2.265 | 3/1 | 41.82 | -3.12<br>146.75 |

| Name | Chemical structure / SMILES | Resolution [Å] / $R_{free}$ [%] | No of binding sites? | Binding site? | | | MST $K_d$ [mM] | cLogP [Mol] | HBA/HBD [No] | tPSA [$Å^2$] | MolLogS [Log(moles/L)] S[mg/L] |
|---|---|---|---|---|---|---|---|---|---|---|---|
| | | | | **BP1** | **BP2** | **BP3** | | | | | |
| 1A18 | 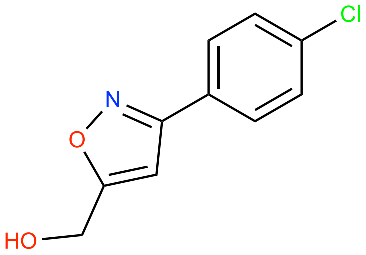<br>OCC1=CC(C2=CC=C(Cl)C=C2)=NO1 | 1.99 / 25.1 | 1 | | ✓ | | S/N too low (1.9) | 1.894 | 3/1 | 41.82 | -3.21<br>128.51 |
| 1A21 | 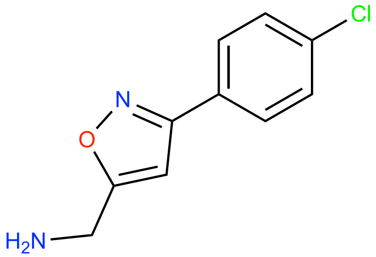<br>NCC1=CC(C2=CC=C(Cl)C=C2)=NO1 | 1.92 / 24.4 | 2 | | ✓[*1] | | Dose–response curve fitting failed | 1.884 | 3/2 | 47.61 | -3.02<br>197.19 |

Abbreviations: BP, binding pocket; cLogP, calculated logarithm of the octanol–water partition coefficient; HBA, hydrogen-bond acceptors; HBD, hydrogen-bond donors; $K_d$, dissociation constant; MolLogS, calculated aqueous solubility (log mol/L); MST, microscale thermophoresis; $R_{free}$, free R-factor; S, solubility; S/N, signal-to-noise ratio; tPSA, topological polar surface area.

**Table S4.** Overview of 4-phenyl-1H-imidazole analogues binding to FtsZ, showing their names, SMILES and chemical structures, data resolution and $R_{free}$ values, the number and location of binding sites, and their calculated drug-like properties.

| Name | Chemical structure / SMILES | Resolution [Å] / $R_{free}$ [%] | No. of binding sites? | Binding site? | | | MST $K_d$ [mM] | cLogP [Mol] | HBA/HBD [No] | tPSA [$Å^2$] | MolLogS [Log(moles/L)] S[mg/L] |
|---|---|---|---|---|---|---|---|---|---|---|---|
| | | | | **BP1** | **BP2** | **BP3** | | | | | |
| Original hit | 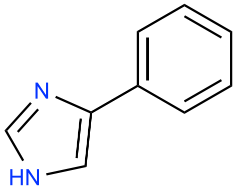<br>C1(C2=CNC=N2)=CC=CC=C1 | 2.30<br>21.8 | 3 | ✓ | ✓ | ✓ | > 10 mM | 1.349 | 1/1 | 24.39 | -1.60<br>3621.01 |
| 1B2 | 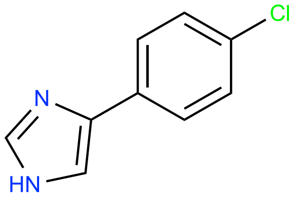<br>C1=CC(=CC=C1C2=CN=CN2)Cl | 1.87 /<br>22.0 | 1 | | ✓ | | S/N too low (2.8) | 2.062 | 1/1 | 24.39 | -3.33<br>82.51 |
| 1B4 | 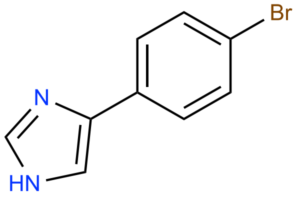<br>C1=CC(=CC=C1C2=CN=CN2)Br | 2.0 /<br>23.4 | 1 | | ✓ | | 0.66 ± 0.24 | 2.212 | 1/1 | 24.39 | -3.28<br>117.57 |

| Name | Chemical structure / SMILES | Resolution [Å] / $R_{free}$ [%] | No. of binding sites? | Binding site? | | | MST $K_d$ [mM] | cLogP [Mol] | HBA/HBD [No] | tPSA [$Å^2$] | MolLogS [Log(moles/L)] S[mg/L] |
| --- | --- | --- | --- | --- | --- | --- | --- | --- | --- | --- | --- |
| | | | | **BP1** | **BP2** | **BP3** | | | | | |
| 1B5 | 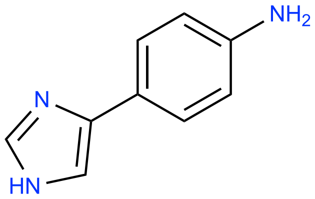<br><br>C1(=CC=C(C=C1)C2=C[N]C=N2)N | 2.12 / 22.7 | 2 | | ✓[*2] | | 4.5 ± 0.5 | 0.122 | 1/3 | 50.41 | -1.51<br>4936.11 |
| 1B6 | 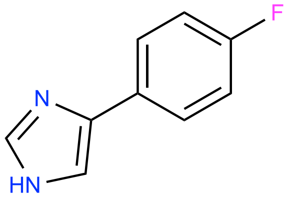<br><br>C1(=CC=C(C=C1)C2=C[N]C=N2)F | 1.90 / 23.4 | 2 | | ✓ | ✓ | Dose–response curve fitting failed | 1.492 | 1/1 | 24.39 | -2.43<br>603.33 |
| 1B7 | 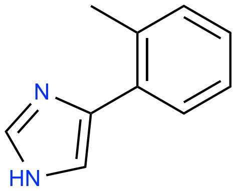<br><br>CC1=CC=CC=C1C2=CN=CN2 | 1.84 / 23.1 | 2 | ✓ | ✓ | | S/N too low (0.8) | 1.548 | 1/1 | 24.39 | -2.37<br>670.75 |

| Name | Chemical structure / SMILES | Resolution [Å] / $R_{free}$ [%] | No. of binding sites? | Binding site? | | | MST $K_d$ [mM] | cLogP [Mol] | HBA/HBD [No] | tPSA [$Å^2$] | MolLogS [Log(moles/L)] S[mg/L] |
|---|---|---|---|---|---|---|---|---|---|---|---|
| | | | | **BP1** | **BP2** | **BP3** | | | | | |
| 1B8 | 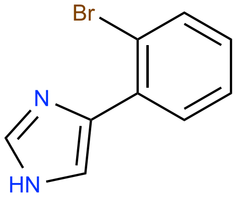<br>BrC1=CC=CC=C1C2=CNC=N2 | 2.13 / 24.1 | 2 | ✓ | ✓ | | 10.2 ± 3.0 | 2.446 | 1/1 | 24.39 | -2.54<br>639.14 |
| 1B9 | 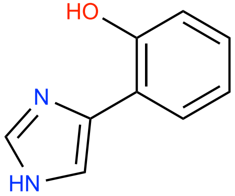<br>OC1=CC=CC=C1C2=CNC=N2 | 2.12 / 22.9 | 1 | | ✓ | | 1.4 ± 0.5 | 0.382 | 2/2 | 44.62 | -2.31<br>785.39 |
| 1B10 | 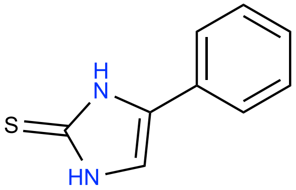<br>C1=CC=C(C=C1)C2=CNC(N2)=S | 1.63 / 22.6 | 2 | ✓ | ✓ | | No binding detected | 2.192 | 1/2 | 24.06 | -1.91<br>2151.56 |

| Name | Chemical structure / SMILES | Resolution [Å] / $R_{free}$ [%] | No. of binding sites? | Binding site? | | | MST $K_d$ [mM] | cLogP [Mol] | HBA/HBD [No] | tPSA [$Å^2$] | MolLogS [Log(moles/L)] S[mg/L] |
|---|---|---|---|---|---|---|---|---|---|---|---|
| | | | | **BP1** | **BP2** | **BP3** | | | | | |
| 1B12 | 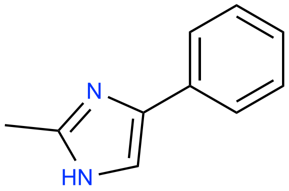<br>C1=CC=C(C=C1)C2=C[N]C(=N2)C | 1.90 / 21.4 | 2 | | ✓ | ✓ | 5.2 ± 1.9 | 1.618 | 1/1 | 24.39 | -2.44<br>571.35 |
| 1B13 | 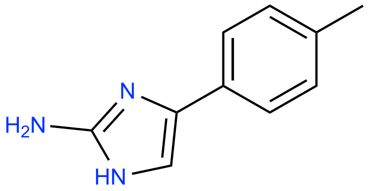<br>CC1=CC=C(C=C1)C2=CN=C(N2)N | 2.07 / 24.4 | 1 | | ✓ | | S/N too low (1.3) | 0.621 | 1/3 | 50.41 | -2.29<br>884.70 |
| 1B14 | 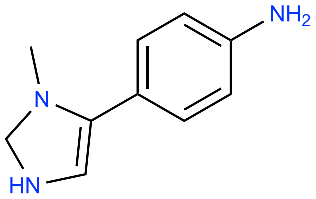<br>CN1C=NC=C1C2=CC=C(C=C2)N | 21.82 / 22.1 | 1 | | ✓ | | 1.02 ± 0.73 | 0.95 | 0/3 | 41.29 | -1.38<br>7333.03 |

| Name | Chemical structure / SMILES | Resolution [Å] / $R_{free}$ [%] | No. of binding sites? | Binding site? | | | MST $K_d$ [mM] | cLogP [Mol] | HBA/HBD [No] | tPSA [$Å^2$] | MolLogS [Log(moles/L)] S[mg/L] |
|---|---|---|---|---|---|---|---|---|---|---|---|
| | | | | **BP1** | **BP2** | **BP3** | | | | | |
| 1B16 | 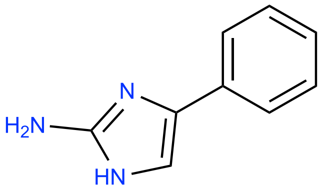<br>C1=CC=C(C=C1)C2=C[N]C(=N2)C | 2.06 / 25.4 | 1 | | ✓ | | > 10 mM | 0.122 | 1/3 | 50.41 | -1.40<br>6389.61 |
| 1B17 | 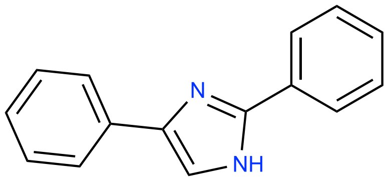<br>C1=CC=C(C=C1)C2=CN=C(N2)C3=CC=CC=C3 | 2.28 / 24.0 | 2 | | ✓ | ✓ | 1.73 ± 0.97 | 3.447 | 1/1 | 24.39 | -4.24<br>12.65 |

Abbreviations: BP, binding pocket; cLogP, calculated logarithm of the octanol–water partition coefficient; HBA, hydrogen-bond acceptors; HBD, hydrogen-bond donors; $K_d$, dissociation constant; MolLogS, calculated aqueous solubility (log mol/L); MST, microscale thermophoresis; $R_{free}$, free R-factor; S, solubility; S/N, signal-to-noise ratio; tPSA, topological polar surface area.

**Table S5.** 2-Phenyl-1H-imidazole analogues binding to FtsZ, showing their names, SMILES and chemical structures, data resolution and $R_{free}$ values, the number and location of binding sites, and calculated drug-like properties.

| Name | Chemical structure / SMILES | Resolution [Å] / $R_{free}$ [%] | No. of binding sites? | Binding site? | | | MST $K_d$ [mM] | cLogP [Mol] | HBA/HBD [No] | tPSA [$Å^2$] | MolLogS [Log(moles/L)] S[mg/L] |
|---|---|---|---|---|---|---|---|---|---|---|---|
| | | | | **BP1** | **BP2** | **BP3** | | | | | |
| Original hit | 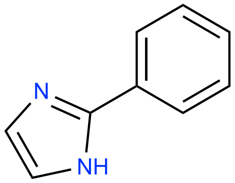<br><br>C1(C2=NC=CN2)=CC=CC=C1 | 1.82<br>22.3 | 2 | ✓ | ✓ | | Dose–response curve fitting failed | 1.349 | 1/1 | 24.39 | -1.46<br>4962.83 |
| 1C1 | 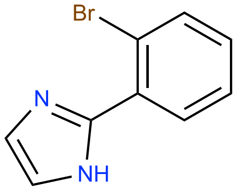<br><br>C1=CC=C(C(=C1)C2=NC=CN2)Br | 1.80 /<br>21.5 | 2 | ✓ | ✓ | | > 10 mM | 1.912 | 1/1 | 24.39 | -2.50<br>704.15 |
| 1C2 | 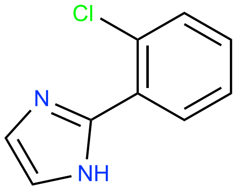<br><br>ClC1=C(C2=NC=CN2)C=CC=C1 | 1.74 /<br>21.1 | 2 | ✓ | ✓ | | S/N too low (1.9) | 1.812 | 1/1 | 24.39 | -3.57<br>48.16 |

| Name | Chemical structure / SMILES | Resolution [Å] / $R_{free}$ [%] | No. of binding sites? | Binding site? | | | MST $K_d$ [mM] | cLogP [Mol] | HBA/HBD [No] | tPSA [$Å^2$] | MolLogS [Log(moles/L)] S[mg/L] |
|---|---|---|---|---|---|---|---|---|---|---|---|
| | | | | **BP1** | **BP2** | **BP3** | | | | | |
| 1C5 | 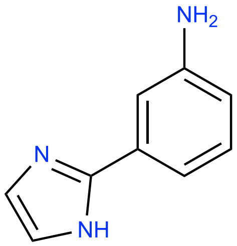<br><br>C1=CC(=CC(=C1)N)C2=NC=CN2 | 2.06 / 23.0 | 1 | ✓ | | | S/N too low (1.0) | 0.122 | 1/3 | 50.41 | -1.07<br>13570.15 |
| 1C9 | 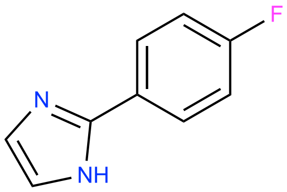<br><br>C1=CC(=CC=C1C2=NC=CN2)F | 1.97 / 22.5 | 2 | ✓ | ✓ | | > 10 mM | 1.492 | 1/1 | 24.39 | -1.86<br>2239.67 |
| 1C10 | 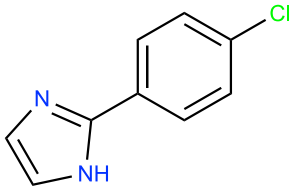<br><br>ClC1=CC=C(C2=NC=CN2)C=C1 | 1.91 / 23.3 | 1 | | ✓ | | 6.85 ± 1.70 | 2.062 | 1/1 | 24.39 | -2.97<br>189.78 |

| Name | Chemical structure / SMILES | Resolution [Å] / $R_{free}$ [%] | No. of binding sites? | Binding site? | | | MST $K_d$ [mM] | cLogP [Mol] | HBA/HBD [No] | tPSA [$Å^2$] | MolLogS [Log(moles/L)] S[mg/L] |
| --- | --- | --- | --- | --- | --- | --- | --- | --- | --- | --- | --- |
| | | | | **BP1** | **BP2** | **BP3** | | | | | |
| 1C14 | 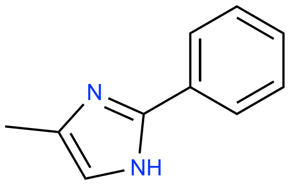<br><br>CC1=CN=C(N1)C2=CC=CC=C2 | 2.26 / 26.1 | 2 | ✓ | ✓ | | S/N too low (2.3) | 1.618 | 1/1 | 24.39 | -2.07<br>1360.00 |

Abbreviations: BP, binding pocket; cLogP, calculated logarithm of the octanol–water partition coefficient; HBA, hydrogen-bond acceptors; HBD, hydrogen-bond donors; $K_d$, dissociation constant; MolLogS, calculated aqueous solubility (log mol/L); MST, microscale thermophoresis; $R_{free}$, free R-factor; S, solubility; S/N, signal-to-noise ratio; tPSA, topological polar surface area.

**Table S6.** Pyrazole-containing analogues binding to FtsZ, showing their names, SMILES and chemical structures, data resolution and $R_{free}$ values, the number and location of binding sites, and calculated drug-like properties.

| Name | Chemical structure / SMILES | Resolution [Å] / $R_{free}$ [%] | No. of binding sites? | Binding sites | | | MST $K_d$ [mM] | cLogP [Mol] | HBA/HBD [No] | tPSA [$Å^2$] | MolLogS [Log(moles/L)] S[mg/L] |
|---|---|---|---|---|---|---|---|---|---|---|---|
| | | | | **BP1** | **BP2** | **BP3** | | | | | |
| Original hit | 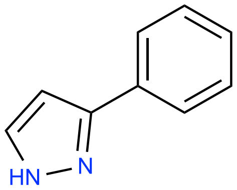<br><br>C1(C2=NNC=C2)=CC=CC=C1 | 1.96 / 21.2 | 3 | ✓ | ✓ | ✓ | > 10 mM | 2.339 | 1/1 | 24.39 | -2.24<br>830.14 |
| 1E1 | 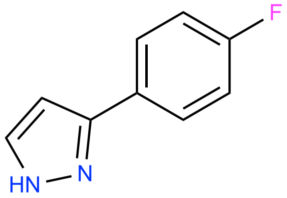<br><br>C1=CC(=CC=C1C2=CC=NN2)F | 1.91 / 23.9 | 3 | ✓ | ✓ | ✓ | S/N too low (1.1) | 2.482 | 1/1 | 24.39 | -2.67<br>344.58 |
| 1E2 | 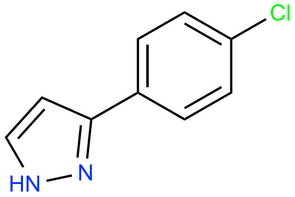<br><br>C1=CC(=CC=C1C2=CC=NN2)Cl | 1.85 / 20.7 | 2 | | ✓ | ✓ | S/N too low (1.2) | 3.052 | 1/1 | 24.39 | -3.53<br>52.05 |

| Name | Chemical structure / SMILES | Resolution [Å] / $R_{free}$ [%] | No. of binding sites? | Binding sites | | | MST $K_d$ [mM] | cLogP [Mol] | HBA/HBD [No] | tPSA [$Å^2$] | MolLogS [Log(moles/L)] S[mg/L] |
|---|---|---|---|---|---|---|---|---|---|---|---|
| | | | | **BP1** | **BP2** | **BP3** | | | | | |
| 1E3 | 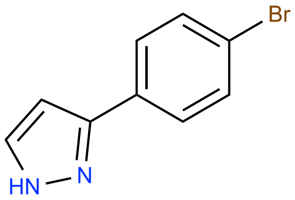<br>C1=CC(=CC=C1C2=CC=NN2)Br | 2.00 / 22.5 | 1 | | ✓ | | S/N too low (3.1) | 3.202 | 1/1 | 24.39 | -3.42<br>85.29 |
| 1E5 | 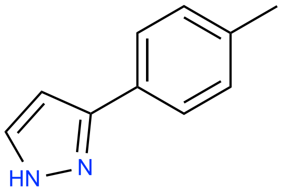<br>CC1=CC=C(C=C1)C2=CC=NN2 | 2.05 / 22.3 | 1 | | ✓ | | S/N too low (3.1) | 2.838 | 1/1 | 24.39 | -3.24<br>90.72 |
| 1E6 | 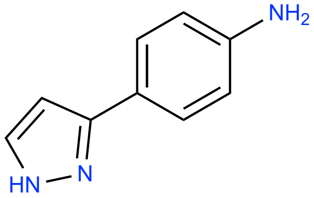<br>C1=CC(=CC=C1C2=CC=NN2)N | 1.88 / 21.3 | 1 | | ✓ | | 2.4 ± 1.2 | 1.112 | 1/3 | 50.41 | -1.49<br>5169.45 |

| **Name** | **Chemical structure / SMILES** | **Resolution [Å] / $R_{free}$ [%]** | **No. of binding sites?** | **Binding sites** | | | **MST $K_d$ [mM]** | **cLogP [Mol]** | **HBA/HBD [No]** | **tPSA [$Å^2$]** | **MolLogS [Log(moles/L)] S[mg/L]** |
|---|---|---|---|---|---|---|---|---|---|---|---|
| | | | | **BP1** | **BP2** | **BP3** | | | | | |
| 1E10 | 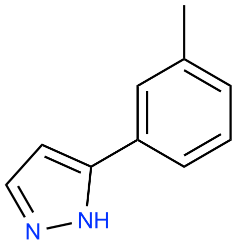<br><br>CC1=CC(=CC=. C1)C2=CC=NN2 | 1.96 / 27.4 | 2 | ✓ | ✓ | | 1.6 ± 0.6 | 2.838 | 1/1 | 24.39 | -2.41<br>621.43 |
| 1E11 | 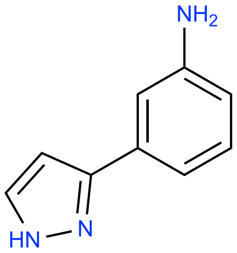<br><br>C1=CC(=CC(=C1)N)C2=CC=NN2 | 1.80 / 23.1 | 1 | ✓ | | | 5.9 ± 3.1 | 1.112 | 1/3 | 50.41 | -1.31<br>7865.83 |
| 1E12 | 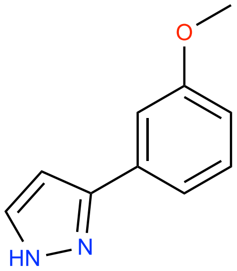<br><br>COC1=CC(C2=NNC=C2)=CC=C1 | 2.05 / 23.1 | 1 | ✓ | | | S/N too low (0.8) | 2.258 | 2/1 | 33.62 | -2.86<br>239.13 |

| Name | Chemical structure / SMILES | Resolution [Å] / $R_{free}$ [%] | No. of binding sites? | Binding sites | | | MST $K_d$ [mM] | cLogP [Mol] | HBA/HBD [No] | tPSA [$Å^2$] | MolLogS [Log(moles/L)] S[mg/L] |
|---|---|---|---|---|---|---|---|---|---|---|---|
| | | | | **BP1** | **BP2** | **BP3** | | | | | |
| 1E13 | 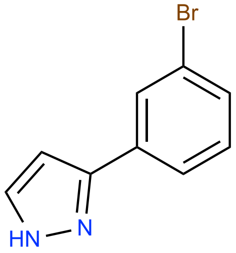<br>BrC1=CC(C2=NNC=C2)=CC=C1 | 1.99 / 25.0 | 2 | ✓ | ✓ | | No binding detected | 3.202 | 1/1 | 24.39 | -3.33<br>104.83 |
| 1E14 | 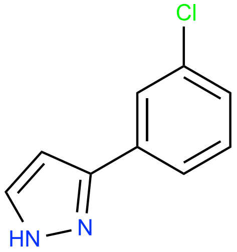<br>ClC1=CC(C2=NNC=C2)=CC=C1 | 1.96 / 22.8 | 2 | ✓ | ✓ | | S/N too low (2.1) | 3.052 | 1/1 | 24.39 | -3.51<br>55.15 |
| 1E15 | 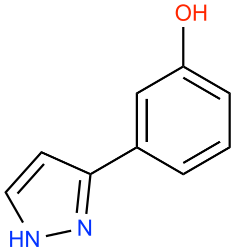<br>OC1=CC(C2=NNC=C2)=CC=C1 | 1.95 / 22.4 | 1 | ✓ | | | S/N too low (2.7) | 1.672 | 2/2 | 44.62 | -1.34<br>7351.28 |

| Name | Chemical structure / SMILES | Resolution [Å] / $R_{free}$ [%] | No. of binding sites? | Binding sites | | | MST $K_d$ [mM] | cLogP [Mol] | HBA/HBD [No] | tPSA [$Å^2$] | MolLogS [Log(moles/L)] S[mg/L] |
|---|---|---|---|---|---|---|---|---|---|---|---|
| | | | | **BP1** | **BP2** | **BP3** | | | | | |
| 1E16 | 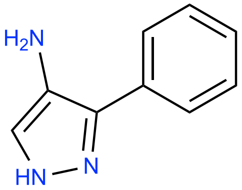<br>C1=CC=C(C=C1)C2=C(C=NN2)N | 2.07 / 22.7 | 1 | ✓ | | | > 10 mM | 1.112 | 1/3 | 50.41 | -1.20<br>10129.65 |
| 1E17 | 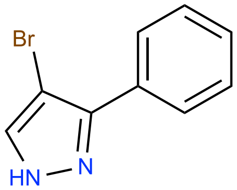<br>C1=CC=C(C=C1)C2=C(C=NN2)Br | 1.92 / 22.4 | 3 | ✓ | ✓ | ✓ | 0.28 ± 0.09 | 2.902 | 1/1 | 24.39 | -2.89<br>284.55 |
| 1E18 | 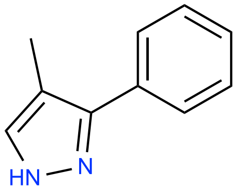<br>CC1=CNN=C1C2=CC=CC=C2 | 1.95 / 23.1 | 3 | ✓ | ✓ | ✓ | 2.0 ± 0.9 | 2.308 | 1/1 | 24.39 | -2.33<br>744.88 |
| 1E19 | 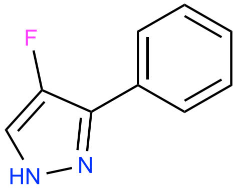<br>FC1=CNN=C1C=2C=CC=CC2 | 2.02 / 24.7 | 1 | | | ✓ | > 10 mM | 2.706 | 1/1 | 24.39 | -2.13<br>1188.60 |

| Name | Chemical structure / SMILES | Resolution [Å] / $R_{free}$ [%] | No. of binding sites? | Binding sites | | | MST $K_d$ [mM] | cLogP [Mol] | HBA/HBD [No] | tPSA [$Å^2$] | MolLogS [Log(moles/L)] S[mg/L] |
|---|---|---|---|---|---|---|---|---|---|---|---|
| | | | | **BP1** | **BP2** | **BP3** | | | | | |
| 1E20 | 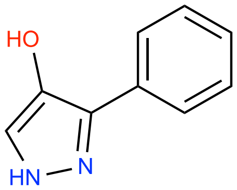<br><br>OC1=CNN=C1C=2C=CC=CC2 | 2.31 / 23.6 | 1 | | ✓ | | > 10 mM | 2.273 | 2/2 | 44.62 | -1.18<br>10476.42 |
| 1E21 | 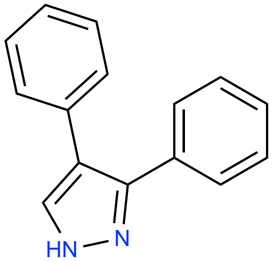<br><br>C=1NN=C(C1C=2C=CC=CC2)C=3C=CC=CC3 | 1.92 / 22.1 | 1 | | | ✓ | 6.3 ± 2.8 | 3.627 | 1/1 | 24.39 | -3.92<br>26.63 |
| 1E22 | 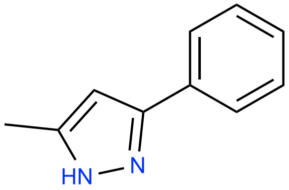<br><br>CC1=CC(=NN1)C2=CC=CC=C2 | 1.98 / 24.3 | 3 | ✓ | ✓ | ✓ | Dose–response curve fitting failed | 2.608 | 1/1 | 24.39 | -2.78<br>262.37 |

| **Name** | **Chemical structure / SMILES** | **Resolution [Å] / $R_{free}$ [%]** | **No. of binding sites?** | **Binding sites** | | | **MST $K_d$ [mM]** | **cLogP [Mol]** | **HBA/HBD [No]** | **tPSA [$Å^2$]** | **MolLogS [Log(moles/L)] S[mg/L]** |
| --- | --- | --- | --- | --- | --- | --- | --- | --- | --- | --- | --- |
| | | | | **BP1** | **BP2** | **BP3** | | | | | |
| 1E23 | 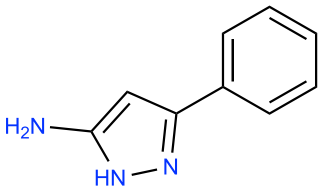<br>NC1=CC(=NN1)C=2C=CC=CC2 | 1.75 / 21.5 | 3 | ✓ | ✓ | ✓ | > 10 mM | 1.962 | 1/3 | 50.41 | -1.67<br>3392.15 |
| 1E24 | 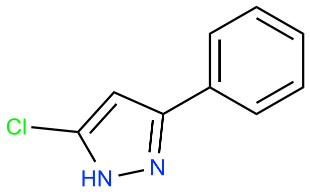<br>ClC1=CC(=NN1)C=2C=CC=CC2 | 1.70 / 22.1 | 1 | | | ✓ | S/N too low (1.2) | 3.276 | 1/1 | 24.39 | -3.48<br>59.46 |
| 1E25 | 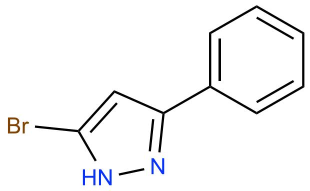<br>BrC1=CC(=NN1)C=2C=CC=CC2 | 1.84 / 22.0 | 1 | | | ✓ | S/N too low (2.2) | 3.426 | 1/1 | 24.39 | -3.29<br>114.46 |

| Name | Chemical structure / SMILES | Resolution [Å] / $R_{free}$ [%] | No. of binding sites? | Binding sites | | | MST $K_d$ [mM] | cLogP [Mol] | HBA/HBD [No] | tPSA [$Å^2$] | MolLogS [Log(moles/L)] S[mg/L] |
|---|---|---|---|---|---|---|---|---|---|---|---|
| | | | | **BP1** | **BP2** | **BP3** | | | | | |
| 1E27 | 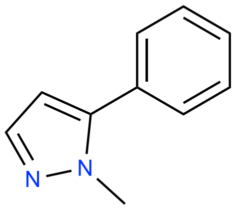<br>CN1C(=CC=N1)C2=CC=CC=C2.Cl | 1.85 / 23.42 | 2 | | ✓ | ✓ | Dose–response curve fitting failed | 2.355 | 1/0 | 15.6 | -1.77<br>2702.15 |
| 1E28 | 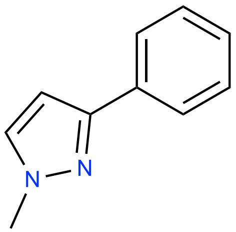<br>CN1C=CC(=N1)C=2C=CC=CC2 | 1.89 / 21.4 | 2 | | ✓ | ✓ | Dose–response curve fitting failed | 2.355 | 1/0 | 15.6 | -1.56<br>4369.77 |
| 1E29 | 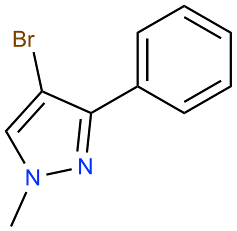<br>CN1C=C(Br)C(=N1)C=2C=CC=CC2 | 1.94 / 23.4 | 1 | | ✓ | | > 10 mM | 3.011 | 1/0 | 15.6 | -2.14<br>1724.58 |

| Name | Chemical structure / SMILES | Resolution [Å] / $R_{free}$ [%] | No. of binding sites? | Binding sites | | | MST $K_d$ [mM] | cLogP [Mol] | HBA/HBD [No] | tPSA [$Å^2$] | MolLogS [Log(moles/L)] S[mg/L] |
|---|---|---|---|---|---|---|---|---|---|---|---|
| | | | | **BP1** | **BP2** | **BP3** | | | | | |
| 1E30 | 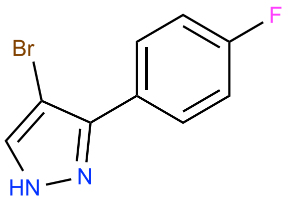<br>FC=1C=CC(=CC1)C2=NNC=C2Br | 1.78 / 22.7 | 1 | | | ✓ | 1.5 ± 0.3 | 3.285 | 1/1 | 24.39 | -3.36<br>105.66 |
| 1E31 | 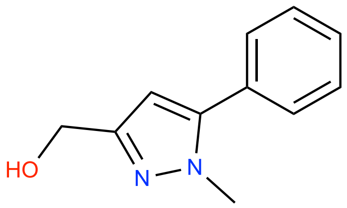<br>CN1C(C2=CC=CC=C2)=CC(CO)=N1 | 1.79 / 22.5 | 2 | | ✓ | ✓ | Dose–response curve fitting failed | 1.317 | 2/1 | 35.83 | -1.19<br>12091.69 |
| 1E32 | 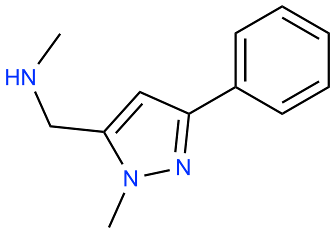<br>CN1N=C(C2=CC=CC=C2)C=C1CNC | 1.97 / 23.8 | 3 | ✓ | ✓[*1] | | S/N too low (1.4) | 1.732 | 2/1 | 27.63 | -1.44<br>7230.85 |

| Name | Chemical structure / SMILES | Resolution [Å] / $R_{free}$ [%] | No. of binding sites? | Binding sites | | | MST $K_d$ [mM] | cLogP [Mol] | HBA/HBD [No] | tPSA [$Å^2$] | MolLogS [Log(moles/L)] S[mg/L] |
| --- | --- | --- | --- | --- | --- | --- | --- | --- | --- | --- | --- |
| | | | | **BP1** | **BP2** | **BP3** | | | | | |
| 1E33 | 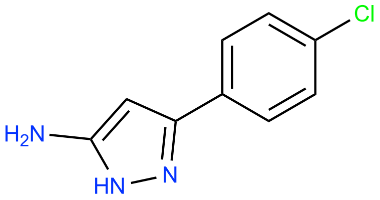<br><br>NC1=CC(C2=CC=C(Cl)C=C2)=NN1 | 1.75 / 21.3 | 1 | | ✓ | | > 10 mM | 1.825 | 1/3 | 50.41 | -3.08<br>159.17 |
| 1E34 | 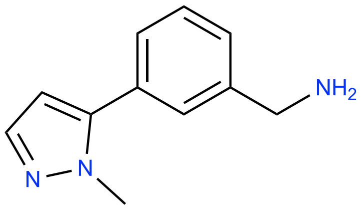<br><br>CN1N=CC=C1C2=CC=CC(CN)=C2 | 2.07 / 23.0 | 1 | | ✓ | | Dose–response curve fitting failed | 1.307 | 2/2 | 41.62 | -0.79<br>30100.95 |
| 1E35 | 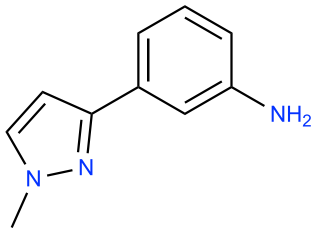<br><br>NC1=CC=CC(C(C=C2)=NN2C)=C1 | 1.86 / 22.1 | 1 | ✓ | | | 7.7 ± 1.7 | 1.128 | 1/2 | 41.62 | -0.80<br>27745.03 |

| Name | Chemical structure / SMILES | Resolution [Å] / $R_{free}$ [%] | No. of binding sites? | Binding sites | | | MST $K_d$ [mM] | cLogP [Mol] | HBA/HBD [No] | tPSA [$Å^2$] | MolLogS [Log(moles/L)] S[mg/L] |
| --- | --- | --- | --- | --- | --- | --- | --- | --- | --- | --- | --- |
| | | | | **BP1** | **BP2** | **BP3** | | | | | |
| 1E37 | 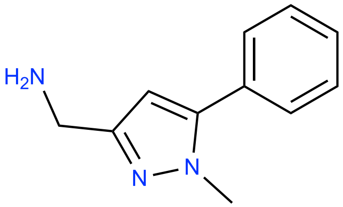<br>CN1C(C2=CC=CC=C2)=CC(CN)=N1 | 1.87 / 21.6 | 3 | | ✓ | ✓[*2] | 0.90 ± 0.35 | 1.307 | 2/2 | 41.62 | -1.16<br>13011.26 |
| 1E38 | 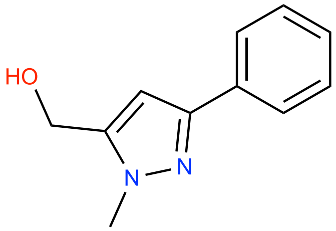<br>CN(C(CO)=C1)N=C1C2=CC=CC=C2 | 1.95 / 21.4 | 2 | ✓ | ✓ | | No binding detected | 1.317 | 2/1 | 35.83 | -1.19<br>12091.69 |

| Name | Chemical structure / SMILES | Resolution [Å] / $R_{free}$ [%] | No. of binding sites? | Binding sites | | | MST $K_d$ [mM] | cLogP [Mol] | HBA/HBD [No] | tPSA [$Å^2$] | MolLogS [Log(moles/L)] S[mg/L] |
|---|---|---|---|---|---|---|---|---|---|---|---|
| | | | | **BP1** | **BP2** | **BP3** | | | | | |
| 1E39 | 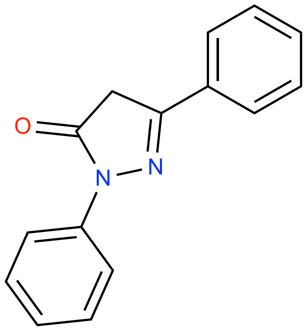<br><br>O=C1CC(C2=CC=CC=C2)=NN1C3=CC=CC=C3 | 1.94 / 23.7 | 1 | ✓ | | | 1.7 ± 0.8 | 2.804 | 2/0 | 32.67 | -2.48<br>777.30 |
| 1E40 | 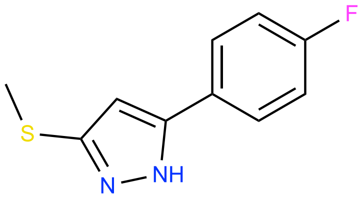<br><br>CSC1=CC(C2=CC=C(F)C=C2)=NN1 | 1.97 / 22.8 | 3 | ✓ | ✓ | ✓ | 4.59 ± 2.00 | 3.041 | 2/1 | 24.39 | -3.51<br>63.85 |

| Name | Chemical structure / SMILES | Resolution [Å] / $R_{free}$ [%] | No. of binding sites? | Binding sites | | | MST $K_d$ [mM] | cLogP [Mol] | HBA/HBD [No] | tPSA [$Å^2$] | MolLogS [Log(moles/L)] S[mg/L] |
| --- | --- | --- | --- | --- | --- | --- | --- | --- | --- | --- | --- |
| | | | | **BP1** | **BP2** | **BP3** | | | | | |
| 1E41 | 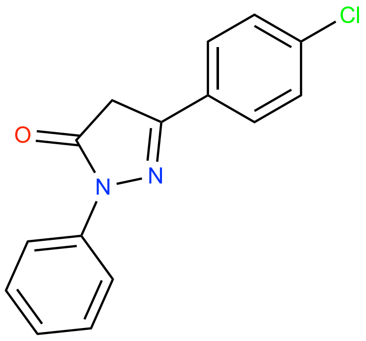<br><br>ClC1=CC=C(C(C2)=NN(C3=CC=CC=C3)C2=O)C=C1 | 1.75 / 21.9 | 1 | ✓ | | | S/N too low (0.8) | 3.517 | 2/0 | 32.67 | -3.55<br>75.44 |

[*1] Analogue binds to novel binding site named BP4. [*2] Analogue binds to new binding pocket named BP5.

Abbreviations: BP, binding pocket; cLogP, calculated logarithm of the octanol–water partition coefficient; HBA, hydrogen-bond acceptors; HBD, hydrogen-bond donors; $K_d$, dissociation constant; MolLogS, calculated aqueous solubility (log mol/L); MST, microscale thermophoresis; $R_{free}$, free R-factor; S, solubility; S/N, signal-to-noise ratio; tPSA, topological polar surface area.

**Figure S1**

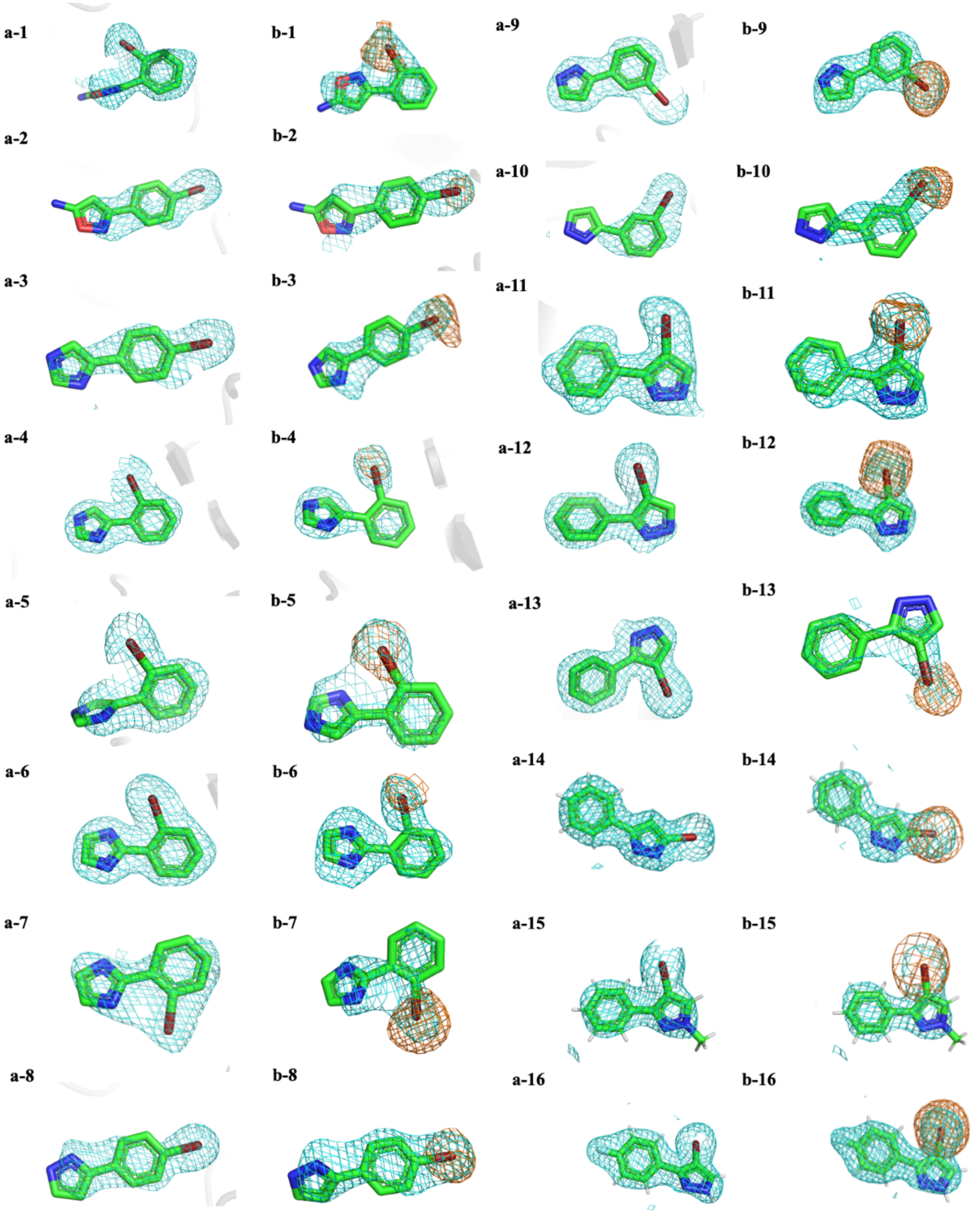

a-1
b-1
a-9
b-9
a-2
b-2
a-10
b-10
a-3
b-3
a-11
b-11
a-4
b-4
a-12
b-12
a-5
b-5
a-13
b-13
a-6
b-6
a-14
b-14
a-7
b-7
a-15
b-15
a-8
b-8
a-16
b-16

**Figure S1.** Comparison of datasets without **a)** and with **b)** the anomalous signal of bromine for analogues 1A2, 1A9, 1B4, 1B8, 1C1, 1E3, 1E13, 1E17, 1E25, 1E29 and 1E30. Unattended Data Collection (UDC) **a)** was initially conducted at a wavelength of 0.9763 Å (12.7 keV) and bromine-containing analogues **b)** were recollected at a wavelength of 0.9050 Å (13.700 keV) above the Br K-edge to maximise the anomalous signal. **a1-a16** represent BP2 of 1A2, BP2 of 1A9, BP2 of 1B4, BP1 and BP2 of 1B8, BP1 and BP2 of 1C1, BP2 of 1E3, BP1 and BP2 of 1E13, and BP1, BP2, BP3 of 1E17, BP3 of 1E25, BP2 of 1E29 and BP3 of 1E30, respectively. **b1-b16** represent the same analogues but with additional bromine anomalous density. Ligand electron density ($2mF_o–DF_c$) is contoured at 1.0 σ (blue) and anomalous difference density for bromine is contoured at 5.0 σ (orange).
